# Condensin I preserves the linear order of human mitotic chromosomes by restraining condensin II and topoisomerase IIα

**DOI:** 10.64898/2026.11.29.769971

**Authors:** Bastiaan Dekker, Ye Zhan, Liyan Yang, Job Dekker

## Abstract

Mitotic chromosomes are among the most recognizable structures of the cell. The chromosomes are built from condensin-generated loops arranged in a helical pattern, but how condensins operate with topoisomerases to organize chromatin internally is unknown. We used Hi-C and Multi-contact-3C in synchronized human cells to determine how condensins cooperate with topoisomerase IIa to organize chromatin within mitotic chromosomes. We found in human cells that the helical turn size varies regionally, with the smallest turns in gene-dense domains. Using inducible degrons to deplete condensin I, condensin II, and topoisomerase IIα (Top2A) alone or in combination, we show that condensin II builds the basic architecture, generating large loops and is responsible for the variable turn size. In the absence of Top2A, both condensins generate smaller loops. Wild type chromosomes become increasingly intermingled upon mitotic entry, through two routes, one dependent on Top2A and one on condensin II. Condensin I restricts intermingling to the interface between neighboring helical turns and without condensin I intermingling mediated by Top2A and condensin II extends to distant domains and masking the variation in turn size. Mitotic chromosome architecture thus emerges from a balance of opposing activities. Condensin II builds the helical scaffold and together with Top2A each promote intermingling. Subsequent nesting of loops by condensin I prevents excessive long-range intermingling to maintain linearly ordered chromosomes.

## Introduction

Upon mitotic entry, chromosomes undergo large structural changes to form rod-shaped chromosomes in metaphase. In the last decade, condensins have been shown to be the principal drivers of this transition by folding chromosomes through ATP-dependent loop formation ^1–6^. In addition, topoisomerase IIa (Top2A) has been shown to be required for sister chromatid separation and to mediate the linear compaction of the chromatid ^7^. While each folding machine is mechanistically well defined, how they work together remains largely unknown.

Mammalian cells have two condensin complexes: condensin II, which is nuclear during interphase and starts loop formation as cells enter prophase, and condensin I which is in the cytoplasm and gains access to the chromosomes after nuclear envelope breakdown. Current models propose that mitotic chromosomes are built from nested loops emanating from a central axis: condensin II first forms large loops of up several hundred Kb, which condensin I subsequently nests by forming smaller loops within these large loops ^5^. The nested loop model fits with the localization seen by microscopy and the different residence times of the two condensin complexes ^8,9^. Whether nesting of loops has a functional role is unknown.

Condensin II is also required for formation of progressively longer-range interactions, up to 10 Mb in chicken DT40 cells. How condensin II mediates these interactions is currently not known. We and others have previously shown that these long-range interactions are consistent with a helical arrangement of loops ^5,10^. Helical coiling of mitotic chromosomes has been observed by imaging and by analysis of sister chromatid exchanges ^6,10^, reviewed in ^11,12^. Helical arrangement is irregular, and handedness can change along chromosomes ^13^. How this helical path of condensins is formed is not known, but it may involve interactions between condensin II complexes and/or occasional bypassing of condensins ^14,15^.

Mitotic chromosomes are also internally entangled as shown by micromechanical studies ^16^ and analysis of multi-contact 3C (MC-3C) data ^17^. Consistent with topological entanglements, e.g., catenation of loops, Top2A has been shown to facilitate chromosome thickening ^7,18^. The presence of entanglements explains the need for topoisomerase II activity during mitotic exit to unfold the mitotic chromosome and form a normal interphase nucleus ^17^. Theory and in vitro experiments show that loop extrusion by condensins can drive topoisomerase-mediated disentanglement by providing directionality to the enzyme ^19–21^, supporting a mechanism for sister separation ^22–24^. However, how coexistence of loop extrusion and topoisomerase II activity facilitates folding and entanglement of chromatin within sister chromatids is not known.

Here, we combine a highly synchronous human cell system with single and double inducible depletions of condensins and Top2A, and analyze mitotic chromosome formation by Hi-C, imaging, and MC-3C. We show that helical turn size varies along mitotic chromosomes and that this variation is established by condensin II. Maintaining it requires condensin I, which prevents excessive intermingling of condensin II loops and Top2A-mediated catenation. Together, our results show that condensin II alone establishes the core architecture of the mitotic chromosome, whereas the nested loop formation by condensin I ensures a linearly ordered chromosome without excessive long-range self-entanglement.

## Results

### A human cell system for synchronous and rapid entry into mitosis

Population-based assays, such as Hi-C, require highly synchronized cell populations to accurately capture dynamic chromatin changes during mitosis. Due to the rapid transitions in chromosome morphology and the estimated speed of condensin-mediated loop extrusion (1-3 kb/s ^4,6^), population-wide synchrony is essential as well as high temporal resolution so that dynamic transitions in chromosome folding during mitosis can be detected and quantified.

We implemented a cell system that allows precise control over entry and synchronous progression through mitosis in human cells. For entry from G2 phase into mitosis cells require active Cdk1. Replacing the endogenous CDK1 gene with a mutant CDK1 gene from *Xenopus* (CDK1as), encoding a Cdk1 variant that can be specifically inhibited with 1NM-PP1 ^25^, we generated a HAP1-derived cell line (HAP1-CDK1as) that can be effectively arrested at the G2-to-prophase transition. In this cell line, part of the native human CDK1 gene is replaced with the *Xenopus* mutant gene while maintaining regulation by the endogenous promoter (Extended Data Fig. 1a). Correct integration and CDK1as protein expression was confirmed by PCR (Extended Data Fig. 1b, Supplementary Fig. 1a) and Western blotting (Extended Data Fig. 1c, Supplementary Fig. 1b).

We determined whether Hap1-CDK1as cells arrest in G2 with 1NM-PP1 and can then be released efficiently after washing out the inhibitor and evaluated the cell cycle stages by DAPI and flow cytometry using phosphorylation of zinc fingers as mitotic marker ^26^. Treatment with 1NM-PP1 for 16 hours efficiently arrested cell populations in G2 as assessed by DNA content and the absence of zinc finger phosphorylation (Extended Data Fig. 1d, Supplementary Fig. 2). Washing out the inhibitor induced efficient entry into mitosis: after 60 minutes over 90% of cells displayed a G2 DNA content and high levels of phosphorylated zinc finger proteins. DAPI-based microscopic analysis of chromosome morphology confirmed the high level of cell synchronization (Fig. 1a): early timepoints after release from 1NM-PP1 were enriched for prophase cells (80% of cells at t = 7.5 minutes), displaying condensed chromosomes enclosed within an intact nuclear envelope as assessed by the smooth surface of the chromosomes. By 10 minutes, cells had transitioned into prometaphase, characterized by nuclear envelope breakdown (NEBD), increased chromosome individualization, and chromosome dispersion. By t = 30 minutes, 80% of cells are in prometaphase. Addition of nocodazole, a microtubule polymerization inhibitor, prevented cells from going through the metaphase-to-anaphase transition and led to prometaphase arrest with mitotic chromosomes dispersed (Fig. 1a, Extended Data Fig. 1e). This cell system provides a powerful reagent for analysis of mitotic events with precise temporal resolution in human cells.

**Fig 1:**
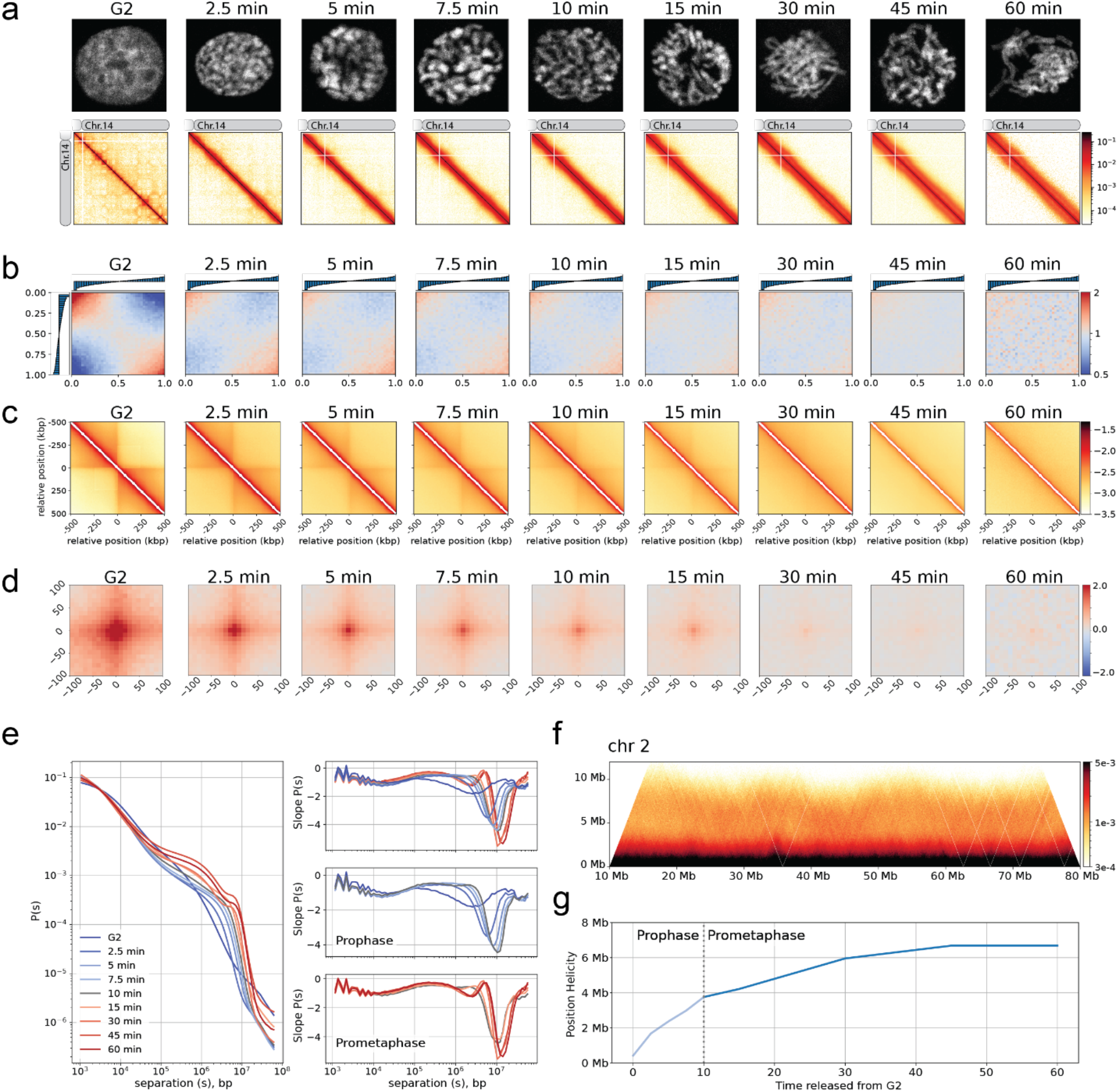
Dynamics of chromosome morphology upon mitotic entry. **a**, Representative DAPI images of changing chromosome morphology at timepoints taken after release from 1NM-PP1 arrested cells, with Hi-C interaction frequency maps of chromosome 14 (17mb-107Mb, binned at 500kb). **b**, Saddle plots to measure compartmentalization cis pairs of heterochromatin (B, top left) and euchromatin (A, bottom right), ranked by G2 eigenvector value 1 (binned at 100kb). **c**, Average interactions heatmap around insulation boundaries. Insulation boundaries were called in G2 (at 25kb). **d**, Distance normalized pile up of enriched pixels ‘dots’, called in the G2 interactions heatmap at 10kb. **e**, Quantification of genome-wide average Hi-C data, where contact frequency *P* was plotted as function of genomic distance *s*. Derivative of P(s) as function of genomic distance on the left. **f,** Hi-C interaction frequency maps (Chr 2: 10-80Mb binned at 50kb). **g**, Quantification of the second diagonal movement based on density plots as a function of time.

### Hi-C analysis of chromosome folding dynamics during mitosis in human cells

We applied Hi-C analysis to G2-arrested HAP1-CDK1as cells, and to cells that progress synchronously through mitosis after release from 1NM-PP1 arrest. Hi-C interaction maps obtained from cells arrested in G2, revealed typical interphase structures, as expected (Fig. 1a, Extended Data Fig. 2). A checkerboard pattern of Hi-C interactions, representing A (euchromatic) and B (heterochromatic) compartments is clearly defined, and can be quantified by principal component analysis, where the first eigenvector (EV1) captures this pattern ^27^. The strength of compartmentalization can then be quantified by plotting Hi-C data as saddle plots ^28^ where loci are ranked by their EV1 value (B compartments to the left/top and A compartments towards the right/bottom; Fig. 1b). Such plots show the enrichment of homotypic A-A and B-B interactions (top left and bottom right) and depletion of A-B interactions (top right and bottom left). In G2 cells compartmentalization is strong, and as cells enter mitosis compartmentalization is rapidly lost (Fig. 1b, Extended Data Fig. 2a,d). While earlier work in chicken DT40 cells described this as a gradual loss extending into late prometaphase ^5^, our results in human cells show that compartmentalization is largely lost by the time cells are in early prophase, i.e., t = 2.5 minutes (Extended Data Fig. 2d). Biological replicates were concordant (Extended Darta Fig. 2a,d).

**Fig 2:**
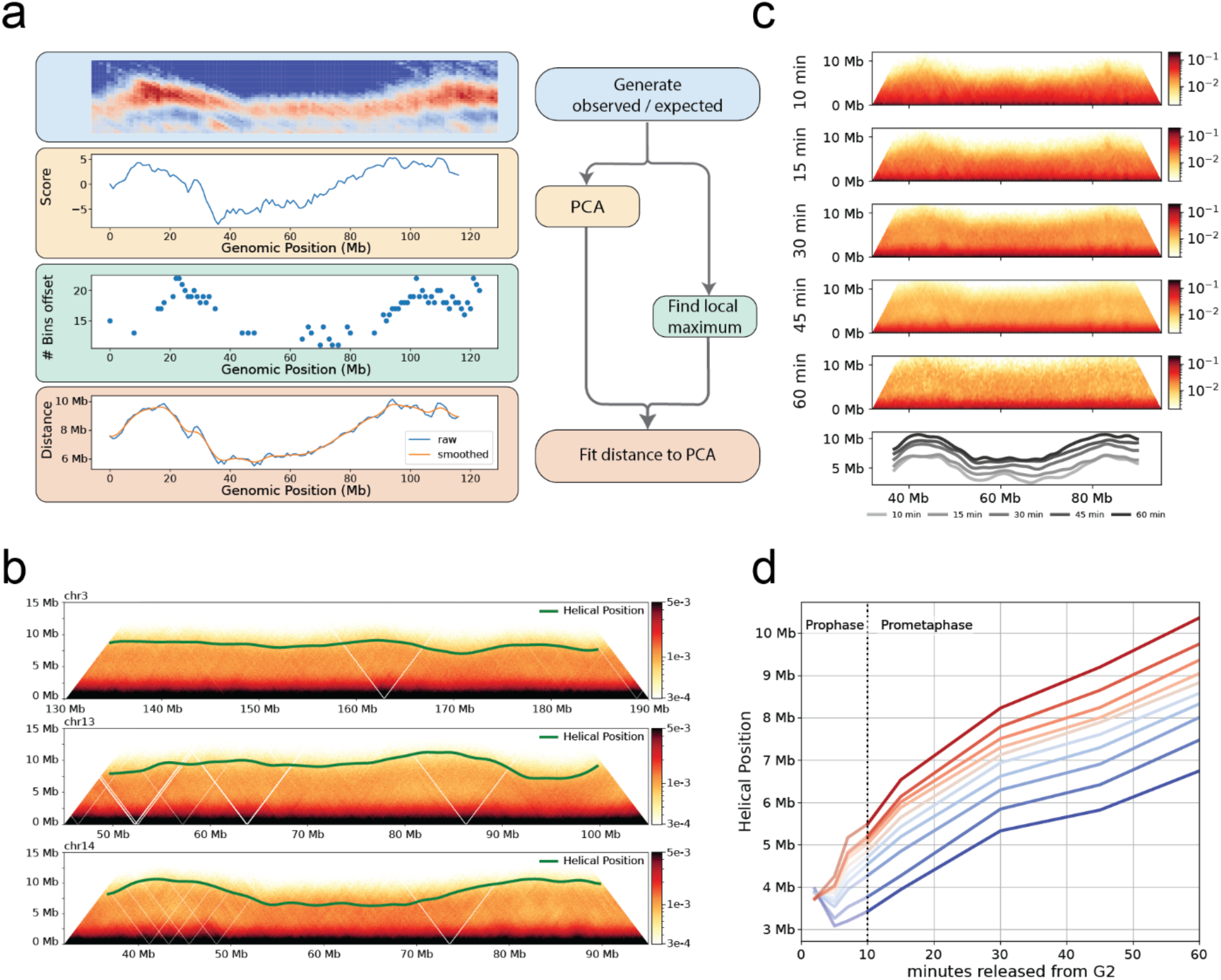
Helical variations along chromosome arms. **a**, Schematic of the method to detect local variation in helicity. **b**, Hi-C interaction heatmaps binned at 50kb for three different regions (Chr 3: 130-200Mb, Chr13: 40-110Mb, Chr14,30-100Mb). Detected pattern for helical variation plotted on top of Hi-c interactions heatmap. **c**, Hi-C interaction heatmaps for timepoints in prometaphase (Chr14: 17mb-107Mb, binned at 500kb) Detection of this variation plotted by the lines below, as time course progresses lines become darker gray. **d**, Average second diagonal distance for each quantile. Quantiles were based t = 60 min second diagonal variation, imposed on each independent detected second diagonal line. Scores ranked based on t = 60 min in the bottom quantiles plotted in blue, and the highest ranked scores in Red.

Furthermore, interphase chromosomes are characterized by the presence of domain boundaries where cohesin is blocked by CTCF bound sites. These boundaries are characterized by insulation: the relative depletion of interactions across these sites ^29^. Insulation, as detected by genome-wide aggregation of Hi-C data around boundaries, is strong in G2-arrested cells (Fig. 1c), and then is lost over time as cells enter and proceed through mitosis (Fig. 1c, Extended Data Fig. 2b,e). Domain boundaries are lost slower than the loss of compartments and are mostly undetectable by early prometaphase. Given that these boundaries depend on both CTCF and cohesin, their loss is likely driven by condensin-mediated eviction of cohesin, as recently described for DT40 cells ^6^, as well as the previously described loss of CTCF binding by late prometaphase ^30^.

Cohesin-mediated chromatin loops between CTCF-bound sites are readily detected in Hi-C maps as enriched pixels or “dots” in interphase cells. We identified dots in G2 cells at 10 kb resolution (Methods) and aggregated Hi-C signals at these sites (Fig. 1d, Extended Data Fig. 2c,f). In G2 cells, these “dots” are strong, as expected. As cells enter mitosis, these looping interactions are progressively lost, and barely detectable by prometaphase. These results are consistent with previous observations in chicken DT40 cells ^5^.

Plotting interaction frequency *P* as a function of genomic distance *s* provides additional insights into chromosome folding, including average loop sizes even when loops are not positioned at specific loci, as is the case during mitosis ^5,6,31–33^. In interphase, *P*(*s*) typically displays a shoulder at around 100-150 kb, which corresponds to the average cohesin-mediated loop size. Previous work in chicken DT40 cells showed that in mitosis this loop size changes to the size of loops generated first by condensin II (up to 4-500 kb), and then by condensin I (100 kb). This characteristic shoulder on *P*(*s*) can most conveniently be determined by plotting the derivative of *P*(*s*), where this shoulder is represented as a local peak in the plot.

We analyzed Hi-C *P*(*s*) plots and their derivatives for Hap1-CDK1as cells obtained across all timepoints. In G2 cells, we detect the expected shoulder in *P*(*s*), and a local peak in the derivative at around *s* = 150 kb, reflecting cohesin-mediated loops (Fig. 1e, Extended Data Fig. 2g). In early prophase, the shape of *P*(*s*) changes with the shoulder becoming broader and moving to larger distances reflecting loops of a range of sizes over 400 kb generated by condensin II. After NEBD (t = 10 min), a further change in *P*(*s*) is detected: the shoulder is now better defined and positioned at ∼300 kb. This coincides with condensin I gaining access to chromosomes. Previous work in DT40 cells showed that condensin I forms loops that are smaller than those made by condensin II. This similar sequence of changes supports the nested loop model ^5^, in which condensin II initiates large loop formation during prophase, followed by formation of additional nested, smaller loops generated by condensin I during prometaphase.

By late prophase, the *P*(*s*) curve flattens for genomic distances up to several megabases, with the appearance of a second diagonal in Hi-C maps by prometaphase (Fig. 1e-g). By late prometaphase (t = 60 min) visual inspection of the Hi-C heatmap shows a second diagonal around 7 Mb. The second diagonal appears to be positioned at different genomic distances along chromosome arms. This variation lowers and broadens the peak in genome-wide averaged *P*(*s*), but a local peak in the derivative of the *P*(*s*) is still detected at 7 Mb. This interaction frequency has been found to be consistent with models where chromosomes acquire a helical arrangement of chromatin loops within the rod-shaped mitotic chromosome ^5,6^.

To facilitate the determination of the average genomic distance at which the second diagonal forms genome-wide, we plotted Hi-C contacts versus genomic distance as density plots ^34^. Plotted this way, the interactions representing the second diagonal appear as a clear peak (Extended Data Fig. 2h). The second diagonal in Hi-C maps (Fig. 1f) initially is detected at a genomic distance of ∼4-5 Mb at early prometaphase (t = 15 min) and then moves to ∼7-8 Mb by late prometaphase (t = 60 min; Fig. 1f,g; Extended Data Fig. 2g). The average speed of this movement over the first 30 minutes is around 3 kb/sec (6 Mb in 30 minutes). However, we find that the movement of the position of the second diagonal varies over time: initially the position changes more rapidly (∼ 5 kb / sec during the first 10 minutes, assuming this feature starts to form at t = 0 minutes, even though a second diagonal is only visually observed during prometaphase), then changes more slowly between t = 10 and t = 30 minutes (∼ 2 kb /sec), and after 30 minutes its position does not change much further (Fig. 1g).

Collectively, these findings support a conserved organization of mitotic chromosomes defined by nested condensin-mediated loops that are organized with a helical bias along the long axis of the chromosome. While this architecture appears conserved across species ^5,10,35^, the size of the helical turns (i.e., the amount of DNA per turn) differs between species: ∼9 Mb in human, ∼10 Mb in chicken DT40 cells, 30 Mb in barley, and 35 Mb in Axelotl.

### The position of the Hi-C second diagonal fluctuates along the genome

At a given time point in mitosis the second diagonal does not occur at a constant genomic distance along the genome: in some chromosomal regions the second diagonal is running at a larger genomic distance than at other positions (Fig. 1f), suggesting that the size of mitotic helical turns is not constant across the chromosomes, but can vary considerably. This variation has not been described before, e.g., for chicken DT40 cells.

We developed a computational approach to determine the position, and the variation in that position, of the second diagonal along the genome. In this approach, we first calculate the average interaction frequency as a function of genomic distance. We then calculate observed divided by this expected interaction frequency for each time point. We also calculate the estimated genome-wide average position of the second diagonal based on density plots (Extended Data Fig. 2h). Then, we apply PCA to a defined section of the interaction heatmap based on the previously determined average position of the second diagonal. We found that the average of the first 3 eigenvectors captured fluctuations in the second diagonal well. To then scale this eigenvector profile to real genomic distance, we determined local maxima in observed /expected interaction frequencies (Fig. 2a, Supplementary Fig. 3). Visual comparison to Hi-C maps showed that this approach produced plots that captured the variation in the second diagonal very well (Fig. 2b, Supplementary Fig. 4). We find that the position of the second diagonal fluctuates along the genome, ranging from 6 to 10 Mb with some variation between replicate time courses (Fig. 1f, 2b, Extended Data Fig. 3).

We reanalyzed published Hi-C data for prometaphase-arrested HeLa cells in the same manner using observed/expected interaction maps (Extended Data Fig. 3a ^31^. We find a similar fluctuation in the position of the second diagonal, showing this phenomenon is not restricted to HAP1-Cdk1as cells. Previously, in similar analyses of synchronized mitotic chicken DT40-Cdk1as cells, no such strong fluctuations in the position of the second diagonal were observed ^5^. Here we confirm that by plotting observed/expected interactions maps: the second diagonal is more evenly positioned in chicken cells (Fig. 3a). This indicates that fluctuations in the second diagonal are not due to potentially altered Cdk1as activity as compared to normal Cdk1. The chicken DT40 experiments, at (t = 30 minutes) were performed without addition of nocodazole. To rule out that nocodazole alters chromosome conformation, we repeated our experiments with HAP1-Cdk1as without adding nocodazole (Extended Data Fig. 3b). We find the same fluctuations in the position of the second diagonal. Similarly, other methods to arrest cells in prometaphase such as addition of colchicine (another microtubule polymerization inhibitor), the proteasome inhibitor MG132, or the APC inhibitors Apcin and Protame, did not alter the variation in second diagonal positions (Extended Data Fig. 3b). We conclude that fluctuations in the position of the second diagonal are not the result of the arresting cells in prometaphase but represent a normal feature of human mitotic chromosomes.

**Figure 3:**
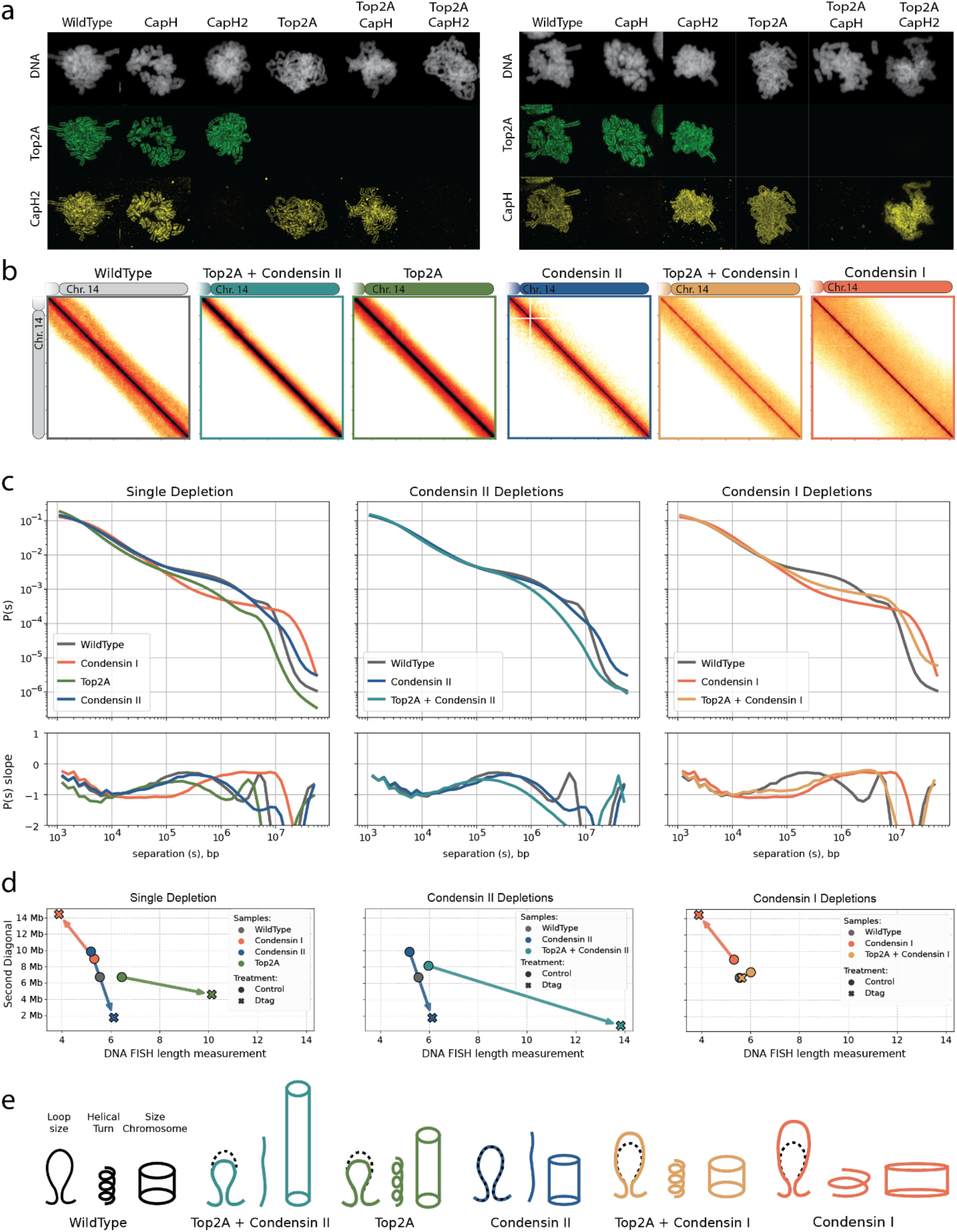
Chromosome folding defects in depleted cells. **a**, Representative confocal microscopy images of prometaphase chromosomes (T=60min) after Dtag treatment. Cell lines indicated on top of each image. Channels: (i) Upper row: DAPI (gray), middle row: Top2A (green), lower row: Caph2 (yellow). (ii) Upper row: DAPI (gray), middle row: Top2A (green), lower row: Caph (yellow)**. b**, Hi-C interaction heatmaps of chr 14 in WT Hap1 or degron induced cell lines. **c**, P(s) scaling plot for prometaphase arrested Hap1 WT or degron induced cell lines. **d**, DNA layer size as function of chromosome length in prometaphase (T=60 min). Each color associated with specific degron induced conditions. Circles are control lines, crosses are degron induced lines. Arrow follows direction after protein degradation. **e**, Schematic overview for mitotic chromosome features in each condition: loop size, helical turn, and chromosome size. Dash lines represent wildtype loop size.

To understand the dynamics of how variation in the second diagonal is established, we tracked its movement across timepoints. In the interaction heatmaps and detection of the second diagonal within each timepoint, variation was observed in early prometaphase (t = 10 min) (Fig. 2c, Extended Data Fig. 3g). To quantify this trend genome-wide, we split genomic regions in quantiles dependent upon the position of the second diagonal at these regions (Fig. 2d; Extended Data Fig. 3f; Methods). When we plot the movement of the second diagonal for the different quantiles, we observe that the overall pattern is the same: for all regions throughout the genome the second diagonal initially moves faster and then slows at later times. The quantiles differ in the speed with which the second diagonal moves at all timepoints, and this results in their different positions, even at very early timepoints.

Next, we determined whether any chromatin features correlate with the fluctuations in the position of the second diagonal. Visual inspection suggested a relationship with large A and B compartments detected in interphase (Extended Data Fig. 3c). Genome-wide, we find that the position of the second diagonal is negatively correlated with A/B compartmentalization (quantified by the first eigenvector of the Hi-C maps) and GC content (Extended Data Fig. 3c, d). The second diagonal position was also negatively correlated with the density of TAD boundaries in interphase cells (Extended Data Fig. 3c, d).

### Role of condensins and topoisomerase IIa in mitotic chromosome morphogenesis

To explore the roles of key factors (condensins and topoisomerase IIa, Top2A) in mediating second diagonal formation in mitotic chromosomes, we generated a series of human cell lines where these factors could be depleted using an inducible degron approach. We generated three Hap1-Cdk1as-derived cell lines in which CAPH (condensin I), CAPH2 (condensin II), or Top2A were fused to the dTAG degron so that each complex could be individually depleted. We generated two Hap1-Cdk1as-derived cell lines where CAPH and Top2A, or CAPH2 and Top2A were both fused to dTAG so that two proteins could be simultaneously depleted (Fig. 3a).

Cells depleted of each individual factor, or both factors in combination, were collected for Hi-C, western blotting, and imaging analysis. First, we confirmed each depletion by western blotting (Extended Data Fig. 4a, Supplementary Fig. 5). In parallel, we performed immunofluorescence to confirm the presence or absence of the targeted factors on mitotic chromosomes (Fig. 3a). Without induction of degradation, all factors localized along the length of the mitotic chromosome core as expected, indicating their localization was not affected by the tagging (Extended Data Fig. 4c). We then degraded each factor in G2-arrested cells, released cells into mitosis and analyzed chromosomes by immunofluorescence at prometaphase. After degradation each targeted factor was undetectable on mitotic chromosomes (Fig. 3a). Additionally, the depletion of one factor did not prevent or alter chromosomal association of the other factors (Extended Data Fig. 4c).

Visual inspection of the Hi-C interaction heatmaps showed each depletion has a unique effect on chromosome structure (Fig. 3b). We first determined how depletion of these factors affected chromosome length as measured by DNA FISH, loop size predicted by *P*(*s*), and amount of DNA per layer along the length of the chromosome ^31^ from density plots, which if a second diagonal is present reflects a helical turn (Extended Data Fig. 4e). For consistency in chromosome length measurements, we used probes targeting chromosome 6 to ensure the same chromosome was measured across all conditions (Extended Data Fig. 4b,d). In control prometaphase cells, chromosome 6 is on average 5.5 µm long (Fig. 3d, Extended Data Fig. 4b)

Consistent with previous data ^5,36^, Hi-C data obtained with cells where condensin II was depleted lacked a second diagonal (Fig. 3c; Extended Data Fig. 4b). Condensin II depletion also slightly lengthened chromosome 6 to 6.1 µm, consistent with a loss of helical coiling (Fig. 3d). In contrast, condensin I depletion shortened chromosome 6 to 3.8 µm on average, and the second diagonal shifted to larger distances, corresponding to a helical turn of 14 Mb (Fig. 3a, d, Extended Data Fig. 4b). Top2A depletion lengthened chromosome 6 further, to 10.1 µm. Surprisingly, the second diagonal remained at 4.6 Mb, indicating that a helical turn is still present, although smaller in size than in wildtype (7 Mb) (Fig. 3a, c). Co-depletion of Top2A and condensin II produced the longest chromosome 6, 13.8 µm, which were long and willowy, with no defined condensin I axis and no second diagonal in Hi-C maps (Fig. 3a-d). Unexpectedly, co-depletion of Top2A and condensin I had minimal effect on chromosome 6 length (5.6 µm), and the second diagonal appeared at a distance similar to wildtype (∼7 Mb) (Fig. 3c,d).

Previously, loop size was found to scale with chromosome length ^37–39^, and therefore we estimated loop sizes by *P*(*s*) plots (Fig. 3c; see Fig. 1e). Across conditions, loop size was inversely correlated with chromosome length (Fig. 3c.d). Among conditions in which condensin I loops were measured, the smallest loops occurred when Top2A was depleted. Depletion of Top2A alone or together with condensin II reduced loops to ∼150-200 kb. Whereas in the presence of Top2A, a condensin II depletion alone, left condensin I loops of ∼300 kb, comparable to wildtype. Condensin I depletion, which leaves condensin II as the main loop extruder, produced the largest loops and the shortest chromosomes. The *P*(*s*) plots showed a broad shoulder from several hundred kb to 3 Mb, indicating that condensin II loops range from hundreds of kb to over 1 Mb, much larger than loops in cells expressing condensin I and II (Fig.3c). Co-depletion of condensin I and Top2A produced loops that are slightly smaller than when condensin I is depleted alone but that are still much larger than those in wildtype, with chromosomes of near-wildtype length (Fig. 3c). These data show that both condensin I and II generate larger loops when Top2A is present.

From these observations, we conclude that chromosome length is inversely related to loop size, but that loop size is not the only determinant of chromosome size (Fig. 3e). There is also a generally inverse relationship between the position of the second diagonal and the length of the chromosome. The large effect to Top2A depletion on chromosome length maybe due to the impact on either loop size or helical turn size, or both.

### Maintenance, but not establishment of regional variation in positioning of the second diagonal is condensin I and Top2A dependent

We next determined for each degron line the kinetics of mitotic chromosome formation by Hi-C analysis throughout synchronous mitosis (Fig. 4a). Depletion of condensin I or II did not change kinetics by which interphase loops and insulation at domain boundaries were lost (Extended Data Fig. 5a, Supplementary Fig. 6). Condensin II depletion appeared to lead to somewhat slower loss of compartmentalization during prophase. We also noted that in cells where Top2A was fused to dTAG initial compartmentalization strength in G2 was reduced as compared to parental cells. This was observed both with and without induction of degradation. Further in these cells, compartmentalization strength was reduced slower as cells progressed through prophase.

**Figure 4:**
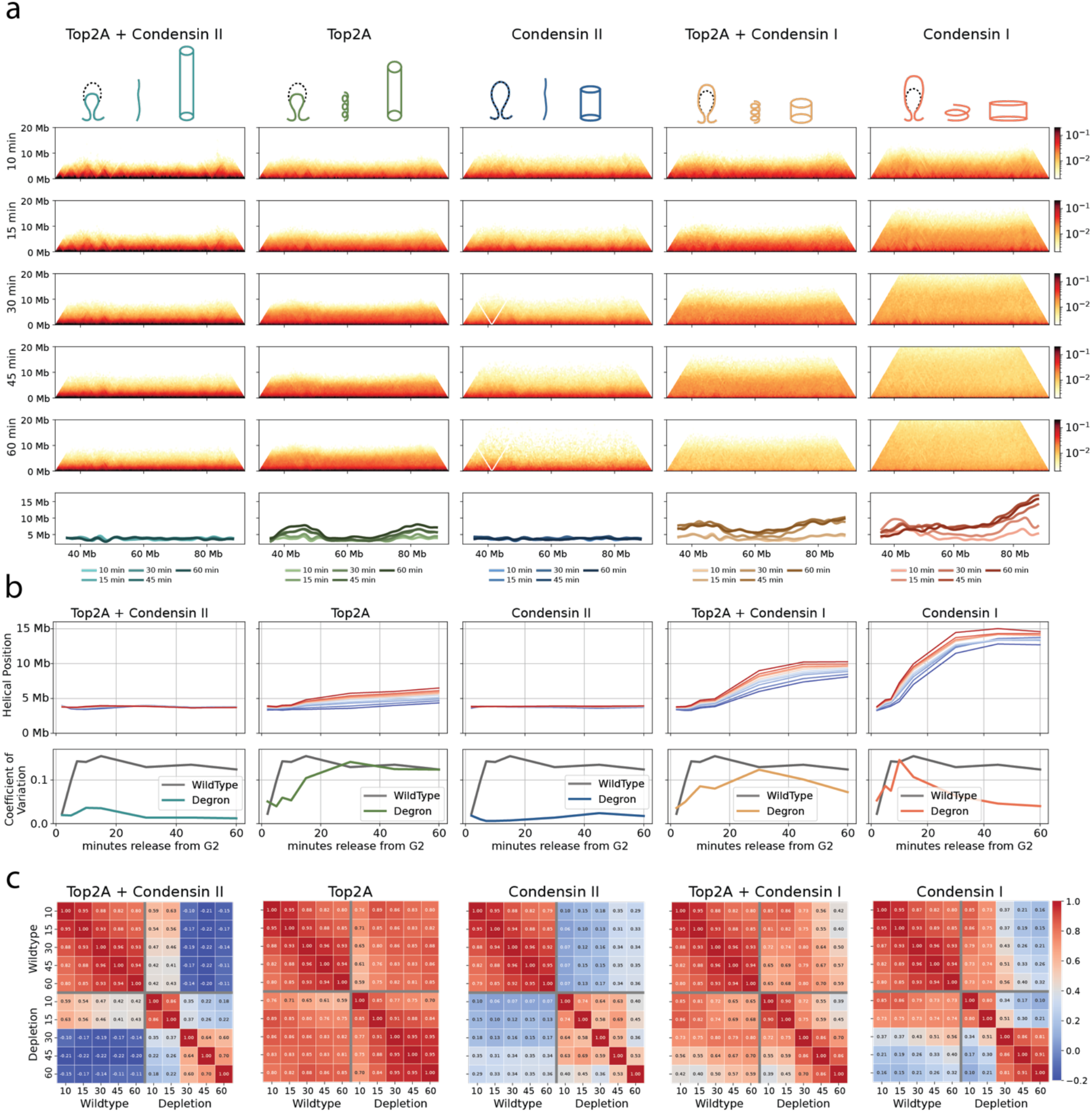
Helical variation maintained in a condensin I dependent manner. **a**, Hi-C interactions heatmaps and quantified second diagonal signal. First 5 rows are Hi-C timepoints, from top to bottom: 10 min, 15min, 30min, 45min, 60min. bottom plot: quantification of the second diagonal signal extract from each Hi-C interaction heatmap at each timepoint. **b**, Top: Quantiles of the second diagonal plotted as a function of time during mitotic entry for each degron condition. Bottom: Coefficient of variance for the quantiles as function of time during mitotic entry. **c**, Spearman correlation between second diagonal quantified signal across conditions and timepoints.

We quantified regional variation in the position of the second diagonal as a function of time for each of the 5 degron lines exactly as described above for control cells. First, we show Hi-C interaction heatmaps for chromosome 14 across timepoints and the position of the second diagonal as examples (Fig. 4a). Second, we show genome-wide positions of the second diagonal over time stratified by wildtype quantiles (Fig. 2e). In addition, we calculated the coefficient of variation across quantiles to quantify the variability of the position of the second diagonal genome-wide (Fig. 4b). By stratifying by wildtype quantiles, a change in regional variation will lead to a convergence of the quantiles and a lower coefficient of variation.

In cells in which condensin II was depleted alone or in co-depletion with Top2A, no second diagonal was observed (Fig. 4a,b, Extended Data Fig. 5b, Supplementary Fig. 7). Although our PCA-based detection reported a signal at ∼4 Mb in these conditions, we attribute it to the main diagonal rather than to off-diagonal interactions, for the following reasons. First, visual inspection shows no second diagonal in observed Hi-C interaction heatmaps, observed over expected interactions heatmaps, or *P*(*s*) plots (Fig. 4a, Extended Data Fig. 6b, Supplementary Fig. 8a,c). Second, the position of this signal shows no regional variation. Third, it remains at a similar position throughout mitosis. We conclude that the formation of the second diagonal, the regional variation in its position and its movement to larger genomic distances are strictly dependent on condensin II.

With Top2A depleted, at each timepoint the second diagonal was present but located at smaller genomic distances compared to wildtype. When we quantified regional variation in its position, we find that it reaches a similar coefficient of variation as wildtype but was delayed early in mitosis (Fig. 4a,b, Extended Data Fig. 5b). This shows that qualitatively the formation of the second diagonal and its regional variation is not Top2A dependent, but in the absence of Top2A the genomic distance at which it occurs is reduced.

In cells where condensin I was depleted, the second diagonal moved faster to larger genomic distances as compared to control cells (Fig. 4a,b). In these cells the regional variation in the position of the second diagonal during prophase was comparable to control cells as calculated by the coefficient of variation but was then greatly reduced during prometaphase (Fig. 4b). These results indicate that condensin I is required for maintaining the variation in helical position.

To confirm our findings, we co-depleted condensin I and Top2A. Strikingly, regional variation in the position of the second diagonal was maintained throughout prometaphase in these cells (Fig. 4a,b). Thus, removing condensin I preserves helical variation in the absence of Top2A, indicating that condensin I maintains it by restraining Top2A. Together with the absence of a second diagonal in condensin II-depleted cells, these results show that condensin II alone establishes both the second diagonal, and its regional variation in its position.

As a complementary approach, we assessed whether the genomic pattern of second-diagonal positions is retained in each condition relative to WT, by calculating the Pearson correlation across genomic bins (Fig. 4c). In control cells, the positions of the second diagonal along the genome are highly correlated for all time points (Fig. 4c, Extended Data Fig. 6d). This indicates that while the position of the second diagonal moves to larger distances as a function of time in mitosis, regional variation in that distance remains the same. As expected, in condensin II depleted cells or in Top2A co-depleted cells, where no second diagonal was observed the correlations with control cells was low at all timepoints.

In condensin I depleted cells positioning of the second diagonal is highly correlated with wildtype and control cells throughout early time points (up to t = 15 min, early prometaphase) (Fig. 4c, Extended Data Fig. 6d, Supplementary Fig. 8b,d). At later time points, this correlation is greatly reduced, also reflected by loss in coefficient of variance (Fig. 4b,c, Extended Data Fig. 6d). Visual inspection of the second diagonal revealed that the second diagonal moved to larger distances especially toward the telomeres. To quantify this progression, we measured the distance to telomere and centromere for genomic bins assigned by each condition’s own quantiles (Extended Data Fig. 5c, Methods). In wild type cells there is no clear relationship between position of the second and proximity to the centromere or telomere, while in condensin I depleted cells the second diagonal position increases with proximity to the telomere. In contrast, in cells in which condensin I and Top2A are co-depleted, the correlation between positions of the second diagonal is high at early timepoints and then remains relatively high till late prometaphase.

Together, these results show that condensin II establishes regional variation in the position of the second diagonal in prophase, and that condensin I opposes Top2A action to maintain the helical variation in prometaphase. In the absence of condensin I, condensin II acts together with Top2A to produce an abnormally large helical turn, in which the regional variation in this feature is lost. These results indicate that Top2A has a key role in internally rearranging chromosome organization.

### Chromatin becomes progressively intermingled during mitosis

Previously, late prometaphase chromosomes were shown to be self-entangled while the interphase genome is relatively unentangled ^17,18,40^. The transition from the entangled mitotic state to the unentangled interphase conformation was shown to be Topoisomerase II-dependent ^17^. To assess the function of Top2A in generating the entanglement status during mitosis, we used our Hap1-Cdk1as cell system to measure the formation of entangled chromatin as cells progress synchronously through prophase and prometaphase.

Entanglement, e.g., the intermingling of chromatin domains, can be detected using multi-contact 3C (MC-3C). MC-3C generates long ligation products of co-occurring interactions (C-walks). C-walks that explore the interface between two interacting chromosomal domains can reveal the extent to which these domains are mixed, or intermingled ^17,34,40^. When two interacting chromatin domains are extensively intermingled, C-walks at such interface will contain multiple interactions between the domains. In contrast, when two interacting chromatin domains touch but are not intermingled, a C-walk derived from this surface only has one interaction between these domains (Fig.5a, ^17,40^.

**Fig 5:**
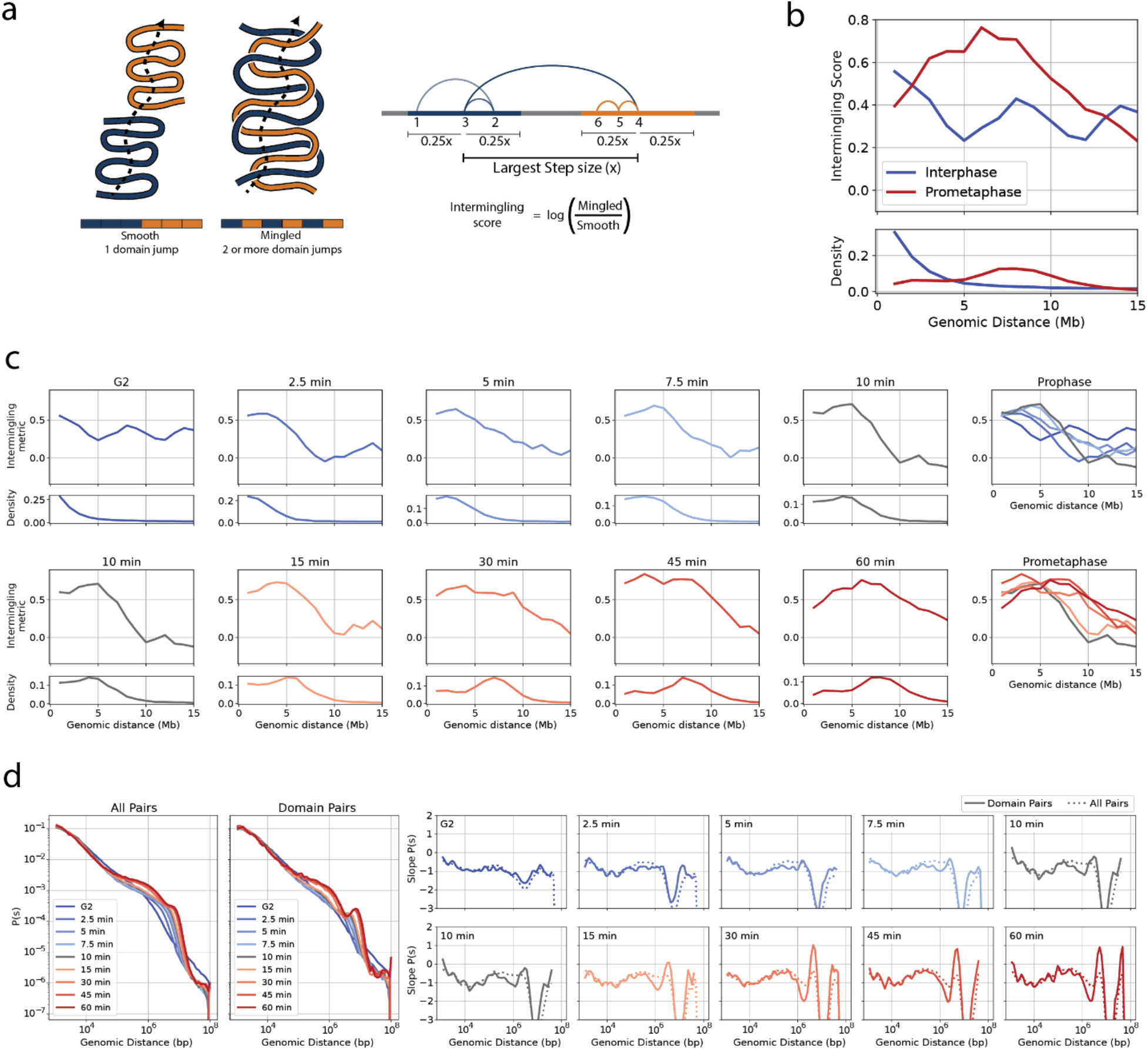
Internal intermingling of mitotic chromosome is established progressively in two stages. **a**, Schematic of two distal domains with two different interfaces between the two domains. Left: both domains touch but have limited interaction surface (smooth/unmingled). Right: both domains are mixed with multiple interactions between the two domains (mixed/intermingled). Right plot: quantification of the intermingling score. Domains are defined by largest step within a C-walk. Log score is calculated by dividing the number of mingled by smooth domains. **b**, Intermingling score for mitotic (prometaphase) and G2 (interphase). Upper plot: the intermingling score plotted as a function of the distance between the two interacting domains. Bottom plot, normalized density plot for distance between C-walks domains. **c**, Intermingling score for each timepoint upon mitotic entry. Intermingling score on top, density on the bottom (like Fig 3b). Time course was split in prophase and prometaphase. Prophase starting in G2 (blue) progressing to t=10 (gray). Second part starting at t=10 (gray) progressing to t=60 (red). **d**, Quantification of interaction frequency *P* as a function of genomic distance *s* for MC-3C. P(s) was plotted for direct pair-wise interactions in all C-walks, or for all direct pair-wise interactions found in only C-walks with two interacting domains. Derivative was of P(s) shown on the right for each individual timepoint. Starting with G2 in blue up to t=60 in red. Dashed line is derivative of all C-walks, solid line is derivative of Domain walks.

We used this concept to develop a quantitative approach to calculate the intermingling scores of domains separated by a given genomic distance (see Methods and Fig. 5a for domain definition). We classified C-walks into two categories: smooth (“non-intermingled”) walks with only one interaction between domains, and mixed (“intermingled”) walks with two or more interactions between the domains. We then define an intermingling (IM) score by calculating the log ratio of the number of intermingled to non-intermingled C-walks (Fig. 5a). Given that IM scores are dependent on the number of fragments of a given C-walk, we calculate average IM scores first for each C-walk length separately and then average these to obtain a single IM score (Extended Data Fig. 7a,b). This approach provides a robust analysis of the intermingling state without introducing bias by differences in the number of fragments per walk.

Using this quantitative approach, we show that cells synchronized in G2 by 1NM-PP1 have a flat IM score profile where IM score fluctuates between 0.2 and 0.5 (Fig. 5b, Extended Data Fig. 7c). IM scores could be reliably calculated for domains separated by up to 15 Mb. For larger genomic distances, especially for mitotic cells, read depth became limited (less than 1% of the total number of walks; Extended Data Fig. 7c), and IM scores calculations became unreliable. In prometaphase, t = 60 min, IM scores increased with a peak emerging at an IM score of ∼0.7 for domains separated by 7-8 Mb. When we plotted the number of C-walks between chromatin domains as a function of their genomic distance, we noted that C-walks representing interactions between domains separated by 7-8 Mb were most frequent. This is consistent with the observation of a second diagonal in Hi-C maps at a similar genomic distance (Fig. 1e-g). This shows that by late prometaphase interactions between chromatin domains separated by 7-8 Mb are elevated, and these domains become the most intermingled in prometaphase as compared to G2. The same pattern of higher IM scores by late prometaphase and extending to the second diagonal distance was observed across three independent biological replicates (Extended Data Fig. 7c). Together, these results agree with previous observations noticing the limited level of mixing of chromatin domains in interphase and the higher degree of intermingling in mitosis ^16,17,40^.

To gain further insight into how chromatin intermingling changes from lower to higher levels during mitosis we determined the IM score as a function of time during mitotic entry in our highly synchronous Hap1-Cdk1as cells (Fig. 5c). During prophase (t = 2.5 min to t = 10 min) intermingling increases to ∼0.7 for domains separated by 5 Mb. For domains separated by larger genomic distances (>10 Mb), the IM scores dropped below the level observed in interphase. This may reflect a change in chromosome morphology where chromosomes become cylindrical in prophase requiring distal domains to become dissociated. This is observed in Hi-C as a drop in long-range pair-wise interactions (Fig. 1e). Together, this shows that domains separated by < 5 Mb become more intermingled, while domains separated by > 5 Mb interact less frequently, and when they interact, they are less intermingled. This pattern was consistent across three biological replicates (Extended Data Fig. 7c).

As cells progress into prometaphase (t = 10 min to t = 60 min) the peak in IM score progressively moved to larger distances, up to 7-8 Mb by late prometaphase (t = 60 min) while the peak IM score remained at ∼0.7 (Fig. 5c, Extended Data Fig. 7c). Notably the shift of the peak in IM score to larger distances coincides with the progressive movement of the second diagonal detected in Hi-C (Fig.1e-g). When we plot the number of C-walks between domains as a function of their genomic distance, we again see this correlation: the genomic distance between most frequently interacting domains shifts from ∼5 Mb at t = 10 min to 7-8 Mb at t = 60 min, as does the peak in IM scores. Altogether, these results suggest that intermingling is established early in prophase for domains separated by up to 5 Mb and then progressively involves domains separated by larger genomic distances.

C-walks that represent interactions between two genomic domains, as defined in Fig. 5a, represent a subset of all C-walks. When we generated *P*(*s*) plots using all direct pair-wise interactions derived from this subset of C-walks, we noticed that the second diagonal was much more prominent as compared to what is observed when *P*(*s*) is calculated using all C-walks. These results indicate that the subset of C-walks connecting distal domains preferentially captures interactions between helical turns. This analysis allowed detection of the second diagonal at earlier timepoints in prophase: while in Hi-C the second diagonal becomes visible in mid prometaphase (t = 30 min), in MC-3C data the first signs of the second diagonal appear as early as late prophase (t = 7.5 min) (Fig. 5d).

Given the intriguing (simultaneous) movement pattern of both the peak in intermingling and position of the second diagonal in Hi-C, we asked whether intermingling behaves differently across neighboring chromosomal regions that vary in helical turn size (Fig. 2). To address this, we classified adjacent regions within chromosome arms as upper regions, those with larger helical turns, or lower regions with relatively smaller helical turns. Then we asked whether intermingling occurs preferentially within or between those regions. Intermingling between two upper regions is shown by the dark blue line, between two lower regions by the orange line, and between upper and lower regions by the gray line. Although minor variations across lines were present, no consistent differences between regions at any timepoint and replicates were seen (Extended Data Fig. 7d).

These results suggest that intermingling is a global, genome-wide feature established in early prophase. This early establishment occurs while condensin II and Top2A are active, whereas intermingling does not increase to higher scores once condensin I becomes active in prometaphase. Entanglements do, however, dynamically move together with the helical turn size. Based on the wildtype results alone, we cannot distinguish whether this rise in intermingling, and the progressive intermingling of domains separated by increasing genomic distances during prometaphase is driven by condensin II or by Top2A activity, or both.

### Interplay between condensins and Top2A determine chromatin intermingling

To determine roles for each condensin and Top2A in generating the intermingled state of the prometaphase chromosome, we used MC-3C to analyze how depletion of these factors affects intermingling. We arrested cells in G2, depleted target proteins or not, and then released cells into mitosis, performing MC-3C for G2-arrested cells, and prometaphase cells. As with wildtype cells described above (Fig. 5a), we applied the same approach to calculate the IM scores across genomic distances.

First, we compared IM scores between G2-arrested and prometaphase-arrested cells for each depletion (Fig. 6a, Supplementary Fig. 9). For all 5 induced degron lines, G2 intermingling levels were low (below 0.4), as in wildtype (Fig. 5b). In every condition, except the double depletion of Top2A and Condensin II, IM scores were considerably higher in late prometaphase compared to G2. In Top2A/Condensin II double depletion IM scores changed only minimally compared to G2, consistent with our observations from the wildtype analysis that both Top2A and condensin II could contribute to intermingling.

**Fig 6:**
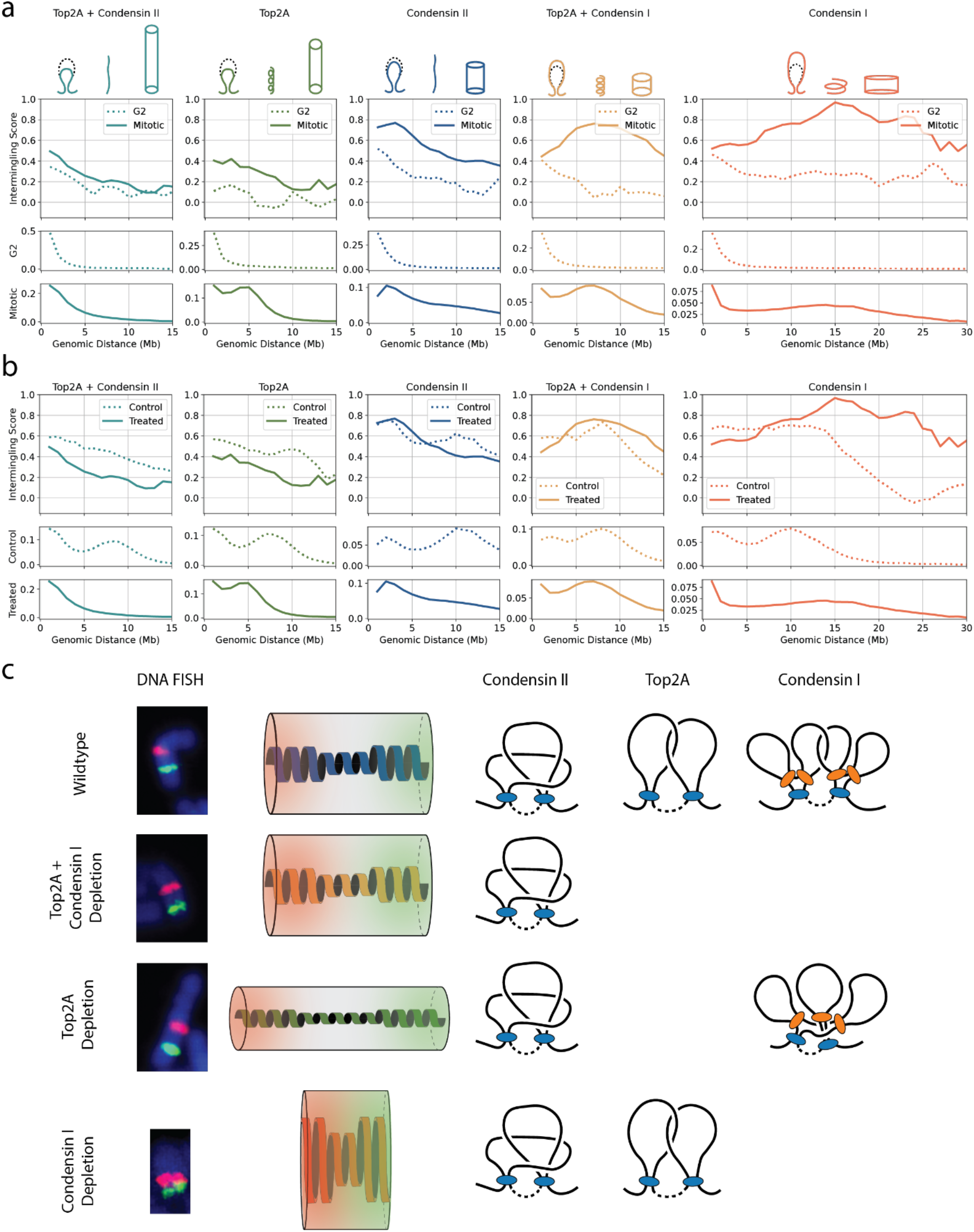
Condensin I controls condensin II and Top2A mediated intermingling. **a**, Intermingling plotted as function of genomic distance for Prometaphase and G2 in each degron depleted cell line. Individual density plot for Cwalk distribution below. Dashed line: G2. Solid line: Prometaphase. **b**, Intermingling plotted as function of genomic distance for control and degron depleted cell line. Individual density plot for Cwalk distribution below. Dashed line: control. Solid line: Depleted. **c**, Model for intermingling pathways in mitotic chromosomes.

To distinguish how each individual factor contributes to intermingling, we first looked at Top2A depletion, given that Top2A has previously been implicated in changing the intermingled state ^16–18^. A comparison of IM scores from cells where Top2A was depleted to its tagged uninduced control in prometaphase, showed that IM scores were reduced (Fig. 6b). However, unexpectedly in the absence of Top2A IM scores still increased compared to G2 cells (Fig. 6a). This suggests that while formation of the intermingled state is partly facilitated by Top2A, a second Top2A independent mechanism must be present. Co-depletion of Top2A with condensin II did not increase IM scores relative to G2. This shows that the increase in intermingling in Top2A depleted cells is dependent on condensin II activity (Fig. 6a).

To further determine if condensin II can drive intermingling we analyzed IM scores from cells in which condensin I was depleted, or co-depleted with Top2A. In both conditions, IM scores increased in prometaphase cells, indicating that condensin II activity can elevate IM scores in the absence of condensin I and Top2A (Fig. 6b). From these analyses we conclude that mitotic chromosomes become intermingled through two processes: one that is Top2A dependent, and one that is Top2A independent. The Top2A independent process requires condensin II, but not condensin I. Consistently, in cells where condensin II only is depleted, IM scores are reduced for loci located at larger genomic distances (9-10 Mb) as comparted to control (Fig. 6a,b). In that condition increased intermingling is only driven by the Top2A dependent process, and in the absence of long-range interactions mediated by condensin II that produce the second diagonal, intermingling is mostly occurring at shorter genomic distances (several Mb).

To determine the influence of condensin I on intermingling, we separated the two intermingling pathways. We first examined the influence on the condensin II-dependent intermingling by comparing condensin II-only chromosomes (Top2A and condensin I co-depleted) with Top2A depletion alone (both condensin complexes active). Intermingling (IM) scores were lower when condensin I was present, indicating that condensin I restrains condensin II-dependent intermingling (Extended Data Fig 8b).

Consistently, when condensin I alone was depleted, the condensin II pathway was unrestrained and the Top2A-dependent pathway was also being active. These cells displayed the highest levels of intermingling, extending over larger genomic distances (up to 30 Mb, Extended Data Fig. 8b). Note that when condensin I is depleted, interactions between loci separated by up to 30 Mb increased compared to control cells and therefore we were able to obtain sufficient numbers of C-walks for domains separated by up to 30 Mb for IM score calculations. These results indicates that Top2A facilitates intermingling over large genomic distances and that process is also inhibited by condensin I. In wild-type cells, condensin I therefore counteracts intermingling in two ways: it restrains condensin II-dependent intermingling, and it prevents Top2A-dependent intermingling from spreading over very large genomic distances.

We previously observed in wildtype cells that the peak in IM occurs at the genomic distance where most inter-domain C-walks occur, shown by density plots (Fig 5c). In condensin I depleted cells both intermingling pathways were unrestrained. For both conditions where condensin I was depleted, IM scores extended beyond the peak in the density plot (Extended Data Fig 8b). While a second diagonal was detected in MC-3C data (Extended Data Fig 8a), intermingling beyond the helical turn in condensin I depleted cells could lead to masking the helical variation seen by Hi-C.

Together, MC-3C data revealed that two processes contribute positively to formation of the intermingled state of mitotic chromosome, one dependent on Top2A, and one dependent on condensin II. The formation of the intermingled state is facilitated by condensin II and Top2A action especially between helical turns, whereas condensin I reduces intermingling at larger genomic distance (Fig. 6c).

## Discussion

Here we uncover two aspects of mitotic chromosome folding that had not been observed before. First, the size of the condensin II-dependent helical turn is not constant along the genome, with active gene-rich domains displaying smaller turn sizes. Second, we find that chromatin domains along mitotic chromosomes become intermingled in two steps: intermingling first increases during prophase for domains separated by up to 5 Mb. Then, during prometaphase, domains separated by increasingly large genomic distances become intermingled, while the level of intermingling remains similarly high. We then uncovered how condensin I, II, and Top2A, individually and combinatorially drive these phenomena to assemble mitotic chromosomes with appropriate dimensions, linear order, and topological state.

Condensin II has two activities: it generates large loops of up to a Mb, and it mediates much longer-range interactions as detected by the appearance of a second diagonal in Hi-C interaction maps. Consistent with these activities, we find that human mitotic chromosomes are folded as nested loops that are arranged in a helical path to form rod-shaped chromatids, like what has recently been observed in other organisms pointing to conserved mechanisms of their formation ^5,10,35^. Modeling showed that a weak preference of consecutive loop bases to be positioned along a helical path is sufficient to generate the second diagonal ^5,6^, This could explain how helicity is introduced but might not explain the regional variation of it.

The regional variation in the position of the second diagonal indicates that chromatin related factors modulate condensin II activity. Different factors associate with euchromatin and heterochromatin and this could alter condensin II’s recruitment and activity. These include histone modifications, the presence of cohesin, the transcriptional machinery, or chromatin accessibility. Condensin II is associated with chromosomes upon mitotic entry, when genes are still being actively transcribed. It will therefore inevitably encounter active polymerases, which could hinder or stall the complex. Although condensins can bypass obstacles in vitro ^41^, some DNA-bound proteins can block condensin II progression ^42–44^. Similarly, condensin II will encounter cohesive cohesin. Depletion of cohesive cohesin prior to mitosis increases the helical turn size ^6^. Sister-resolved Hi-C shows that cohesive cohesin accumulates predominantly around TAD boundaries ^45^. We observe a correlation between helical turn size and TAD boundaries. Condensin II stalling at cohesion sites, or a high density of inter-sister connections may be impediments to helical turn formation.

While condensin II is required for the formation of the second diagonal in Hi-C maps, condensin I and Top2A influence its position. We show that the presence of Top2A increases the helical turn size whereas condensin I opposes growth of the helical turns. Without Top2A condensin I and II generate smaller loops, and thus the amount of DNA per turn would be smaller when the same number of loops make up a turn. Alternatively, Top2A may stimulate helical turn formation independent of its effect on loop size. With high temporal resolution and MC-3C data, we show that helicity and its regional variation arise in prophase and are maintained into late prometaphase. That this early establishment depends only on condensin II aligns with our finding that condensin II alone can establish the mitotic architecture. It contrasts with previous results suggesting that helicity was established later, in prometaphase ^5^.

The regional variation in helical turn size described here aligns with earlier microscopic observations. The Laemmli lab has shown that AT-rich and GC-rich domains, correlated with B and A compartments respectively, differ in the path of the chromosome axis. AT-rich domains displayed larger coils, and GC-rich regions appeared more straight, consistent with our results. Microscopy-based observations have described both condensin complexes and Top2A as non-uniformly distributed. Condensin staining was either described as discontinuous ^46^, or in dual staining as alternating ^2,8,47^. Changes in local levels of bound condensin II could alter the local turn sizes. Finally, the axial path of Top2A has been characterized by patterns of coiled and uncoiled regions, or half helical segments ^13,48^. It would be interesting to determine whether this pattern correlates with A and B compartments.

How condensin II facilitates helical chromosome formation is currently not known. Helicity has been confirmed by imaging and by analysis of patterns of sister chromatid exchanges ^6,10–12^. However, how condensin II complexes become arranged in such higher order assemblies is not known, but it may involve direct interactions between condensin II complexes. Any proposed mechanism must explain how the size of the helical turns becomes progressively larger till it stops increasing by late prometaphase, and it must explain the regional variation in helical turn size we describe here.

It has been proposed that condensin II complexes may bypass one another freely and generate multi-Mb overlapping loops and that the second diagonal in Hi-C maps (or as observed by imaging as “fold backs”) represent these very long-range interactions ^15^. The continuous movement of the second diagonal to larger genomic distances is then explained by continued loop extrusion. In this model, regional variation in the position of the second diagonal would point to different average rates of extrusion in gene dense regions vs. gene poor region. While this model explains the emergence of the second diagonal, several observations suggest this model does not explain all structural features of mitotic chromosomes. First, free bypassing would not result in condensins being enriched in the central core of the chromatid ^6^, unless mitotic chromatin is assumed to repel itself ^15^. Self-repulsion seems unlikely given that mitotic chromatin condenses into a single mass in the absence of condensins and thus is self-attractive ^5,6,49^. Second, if the second diagonal were a loop extrusion driven structure, the speed of that extrusion must be an order of magnitude higher than the speed with which it forms the first loops during prophase, and similarly at least 10 times higher than the rate of extrusion which has been observed in single molecule experiments ^4^, as we recently discussed ^6^. Third, by modeling it was suggested that with by-passing no obvious helical patterns emerged in contrast to other imaging experiments and sister chromatid exchange patterns ^6,10–12^ that show chromosomes have a helical aspect.

An alternative model is that condensin II complexes extrude loops till they encounter one another and then remodel at the base of the loop, absorbing neighboring complexes and loops. This would produce the very long-range interactions that produce the second diagonal, without extreme extrusion speeds. When this occurs progressively, it would result in movement of the second diagonal and potentially forming a helical turn as soon as complexes encounter each other resulting in early helicity as we have seen in prophase. In this model axial enrichment of condensins would be maintained as long as the condensin complexes remain associated with each other. However, this model also assumes a condensin II activity that has not been observed before, i.e., stepwise absorbing entire loops within their extruded loops. Also, how a helical arrangement of loops bases would form is not explained. Clearly, more studies are required to determine how condensins interact with each other within mitotic chromosomes.

Previous studies indicate that by late prometaphase, chromatids are self-entanglements ^16–18^. Self-entanglements could increase mechanical stability and rigidity to withstand pulling forces during anaphase ^16^. With isolated chromosomes, Top2A-induced relaxation only partially reduced chromosome stiffness, suggesting additional mechanisms for generating rigidity ^16^. Recent physical measurements revealed heterogeneity in stiffness along chromosome arms ^50^, supported by earlier observations where force extension occurred predominantly between “condensin centers” ^46^. General intermingling as we detect here could contribute to the overall stiffness of mitotic chromosomes, but other processes may well contribute.

We find that mitotic chromatin becomes intermingled in two steps and through two processes (Fig. 6c). Intermingling first increases in prophase for loci separated by up to 5 Mb, which then extends to larger genomic distances in prometaphase. Top2A contributes to intermingling, suggesting that topological entanglements between loops, e.g., catenations, are formed. Chromosomes also become intermingled in the absence of Top2A, in a condensin II-dependent manner. How might condensin II generate intermingled chromatin domains? We cannot rule out that Top2B catenates some condensin II loops in early prophase. However, the extensive intermingling in prometaphase is unlikely to involve Top2B, which is no longer chromosome-associated at this stage ^51,52^. This temporal difference of Top2A and Top2B association with chromosomes may explain why condensin II-only (in the absence of Top2A) chromosomes can individualize their sisters, whereas condensin I-only (in the absence of Top2A) chromosomes cannot (Extended Data Fig. 4).

In the absence of Top2A, condensin II loops may intermingle non-topologically (Fig. 6c). Loops can be considered ring polymers, and sufficiently large rings can intermingle when one threads through another ^53^. This may occur spontaneously in the densely packed mitotic chromosome, or may be facilitated by condensin II activity, including loop extrusion or its poorly understood role in forming helical chromosomes. Notably, intermingling peaks at the distance of the second diagonal, and both are condensin II-dependent, suggesting a link. This implies that chromatin domains separated by one helical turn preferentially intermingle, consistent with imaging of barley mitotic chromosomes showing intermingled loops between neighboring helical turns ^10^.

In cells where Top2A and condensin II are co-depleted, chromosomes did not become intermingled, indicating that condensin I does not drive intermingling on its own. It is possible that the loops generated by condensin I are too small to become non-topologically intermingled. The elevated levels of intermingling observed in condensin II-depleted cells would then be solely driven by Top2A activity.

Condensin I could modulate intermingling in various ways. First, we find that condensin I restricts high levels of intermingling by condensin II. Smaller nested condensin I loops may prevent the non-topological threading. Second extrusion by condensin I may actively resolve intermingled chromatin, as suggested by polymer simulations ^19,22^ and previous experiments in Drosophila ^24^. Condensin I activity therefore prevents extensive Top2A-dependent intermingling, keeping intermingling at the local interface between adjacent helical turns.

When condensin I is depleted both pathways of intermingling are unchecked. Leading to the highest level of intermingling that extends up to chromatin domains separated by 30 Mb. This is illustrated by our DNA FISH experiments for chromosome 6 that show that two 15 Mb domains separated by 30 Mb are well separated in normal prometaphase cells, but are found in close contact, and sometimes even overlap, in cells where condensin I was depleted (Extended Data Fig. 4D, and Fig. 6c). This implies that the 30 Mb separating both domains is extensively intermingled with both. Thus, in the absence of condensin I, domains separated by large genomic distances start to intermingle and mix along the long axis of the chromosomes. As a result, the clear linear ordering of chromatin that characterizes normal mitotic chromosomes and is readily observed in chromosome banding analyses, is lost. Extensive mixing may also explain why the regional variation in helical turn size appears to be lost at late prometaphase (t = 30 min) after condensin I depletion. As intermingling progresses, mixing extends beyond loops at the interface between neighboring helical turns, obscuring the helical arrangement and the regional variation, and weakening of the second diagonal ^5^ (Extended Data Fig. 6).

We conclude that intermingling levels rise with condensin II loop formation and helical chromosome formation and that condensin I counteract extensive intermingling by restricting mixing to the interface between neighboring helical turns (Fig. 6c). This reconciles our data with models that loop extrusion promotes disentanglement, while physical measurements support the notion that mitotic chromosomes are internally entangled. Both are true but are mediated by a different condensin complex: condensin II promotes entanglement whereas condensin I counteracts both condensin II and Top2A-dependent intermingling.

Given that condensin II-only chromosomes are adequately compacted and intermingled, why do cells require condensin I and Top2A? First, Top2A is required for separating sister chromatids. Second, in the presence of Top2A, we find that condensin I is required to prevent excessive long-range intermingling. The presence of condensin I ensures chromatin is linearly ordered along the long axis of the chromatids. Together with sister chromatin cohesion, this may be important for accurate sister chromatid exchanges that can occur during mitosis ^54^.

## Methods

### Cell culture

Hap1 Cells (Horizon Discovery (C859)) were cultured in Iscove’s Modified Dulbecco’s Medium (IMDM, Gibco, 31980097) at 37°C and 5% CO2. Media was supplemented with 1% penicillin-streptomycin (Gibco, 15140122), and 10% Fetal Bovine Serum (Gibco, 16000069).

### CDK1as Clone (Tagging all lines)

For endogenous tagging of Hap1 cells sgRNA’s were cloned in the pSpCas9(BB)-2A-Puro (PX459) V2.0 (Addgene 62988). The PX459 plasmid was digested with BbsI (NEB, R0539), sgRNA primers were annealed and phosphorylated prior to ligation in the linearized PX459 vector.

Using Gibson Assembly (NEBuilder HiFi DNA Assembly Master Mix, NEB, E2621L) homology templates were assembled in the pENTR221 kanamycin vector as backbone, with 1kb homology arm length. Prior to any Dtag we first introduced the xCDK1as targeting the endogenous CDK1 at exon two. xCDK1as (Gift from Earnshaw lab) served as template to amplify xCDK1as cDNA starting at exon two and after. cDNA followed by T2A-Zeocin-BGHR were ligated into pENTR221 backbone. IN the background of the Hap1 tagged xCDK1as cell line all Dtag tagged genes were generated. For CAP-H and CAP-H2 the C-terminal was targeted with POI-Dtag-Halo-T2A-Blasticidin. Targeting Top2A the N-terminal side was used with homology arms consistent of: Blasticidin-T2A-Dtag-Top2A.

Plasmids constructed after Gibson Assembly were purified with ZymoPURE II Plasmid Midiprep kit (Zymo Research, D4201). Additional cleanup was done with phenol chloroform extraction and ethanol precipitation. Transfection of Hap1 cells was done with Turbofectin 9.0 (Origene, TF81001) following recommended protocol.

### Cell synchronization

Synchronization of Hap1 xCDK1as in G2 and released into prometaphase were done as follows. 1.2×10^6 cells were seeded and grown for 24 hours in T300 Flask (MidSci, TP90301). 16 Hours prior to release of G2 0.8 µM 1NM-PP1 (Sigma, 529581) was added. For degradation of DTag tagged proteins 1 µM DTAG-V1 (To-cris, 6914) was added 3 Hours prior to release for: Top2A, Top2A + CAP-H, and Top2A + CAP-H2. For Cap-H and CapH2 tagged cell lines 1 µM DTAG-V1 was added 15 hours prior to release in prometaphase. Subsequently, G2 synchronized cells were washed 3x for 5 min with IMDM media. After last wash 50 ng/ml nocodazole (Sigma, M1404) was added to IMDM with or without the presence of 1 µM DTAG-V1. Cell synchronization using other mitotic arrests were performed similar with exception of the last step by omitting nocodazole or using other chemicals: 5μM MG132 (Sigma, C2211), 12.5 μM protame (R&D systems, I-440-01), 25 μM Apcin (Sigma SML1503-5MG), 0.1 μg/ml Colcemid (Sigma, 10295892001).

### Western Blot

Cells were lysed in Ripa buffer (ThermoFisher Scientific, 89900) supplemented with Turbonuclease (Fisher Scientific, NC0298896), and protease inhibitor (ThermoFisher Scientific, 78430). Protein concentrations were measured with Pierce 660nm Protein Assay (ThermoFisher Scientific, 22660). Lysates were denatured in Pierce lane marker reducing sample buffer (ThermoFisher Scientific, 39000), for 5 min at 95°C. Samples were run on NUPAGE 4-12% Bis-Tris (ThermoFisher Scientific, NP0322) with NUPAGE MOPS running buffer (ThermoFisher Scientific, NP0001), afterwards transferred in Pierce 10x western blot transfer buffer, methanol free (ThermoFisher Scientific, 35045) onto a nitrocellulose membrane (0.2 µm; Bio-Rad, 1620112). Membranes were blocked for 1 hour at RT in 5% milk Tris-buffered saline with 0.1% tween (TBST). Primary antibody was diluted in 5% milk with TBST and incubated overnight at 4°C. Next day, membranes were washed 3x 5 min with TBST at RT followed by secondary antibody for 1 hour in 5% milk in TBST. Finally, membranes were washed 3x 5 min with TSBT at RT before developing with SuperSignal West Dura extended duration substrate (Thermo Fisher Scientific, 34076) and analyzed with Bio-Rad ChemiDoc system. Antibodies and dilutions used: 1/1000 Anti-CapH (Sigma HPA003008), 1/1000 Anti-CapH2 (Sigma HPA067932), 1/1000 Anti-Top2A (Proteintech 66541), 1/1000 Anti-PSTAIR (Sigma P7962), 1/5000 Anti-GAPDH (Cell Signalling, 2118), Anti-rabbit-lgG-HRP (Cell signaling Technology, 7074) 1/1000, Anti-mouse-lgG-HRP (Cell signaling Technology, 7076) 1/1000.

### Flow cytometry

For cell cycle analysis by flow cytometry cells were fixed with 2% paraformaldehyde in PBS. PFA was washed out with three PBS washes, 5min at 500xg. Cells were permeabilized and blocked with blocking buffer (3X BSA in PBS with 0.1% Triton X-100) for 30 min at RT. Primary antibody was diluted in blocking buffer and incubated for 1 hour at RT. After primary antibody incubation cells were washed 3x with PBS and incubated with secondary antibody in blocking buffer in addition to 10μg/ml Hoechst 33342 (Fisher Scientific, H1398) for 1 hour at RT. Finally, after 3x PBS wash samples were analyzed using a MACSQuant VYB. Antibodies used: 1/1000 HpTGEKP-Antibody (Biolegends, 678902)

### Immunofluorescence (Imaging)

Counting mitotic index fixed cells (2% PFA, see flow cytometry) were spun onto slides with a cytospin. Slides were briefly washed with PBS before mounted with Prolong diamond with DAPI (ThermoFisher Scientific, P36962). Images were made with a widefield microscope, Nikon Eclipse Ti microscope, using an Apo TIRF, N.A. 1.49, 60× oil immersion objective (Nikon).

For antibody staining of mitotic chromosomes, mitotic cells were harvested and resuspended in HKMC buffer (10 mM HEPES-KOH (pH 7.5), 100 mM KCl, 2 mM MgCl2, 0.5 mM CaCl2) with 0.1% Triton X-100 for 30 seconds. After permeabilization cells were fixed in a 2% PFA in HKMC buffer for 10 minutes before cytospinning at 800xg for 5 min. Slides were incubated for 1 hour at RT in blocking buffer (3% BSA in KCM buffer, 120 mM KCl, 20 mM NaCl, 10 mM TrisHCl, pH 7.5, 0.5 mM EDTA, 0.1% (v/v) Triton X-100). Primary antibodies were diluted in blocking buffer and slides were incubated for 2 hours at RT before washed in KCM buffer alone. Secondary antibody was diluted in blocking buffer and incubated for 1 hour at RT prior to washing slides with KCM three times and a final wash with water. Slides were air dried and mounted with Prolong glass (Invitrogen, P36980). Imaging was performed on a Leica Stellaris 8 confocal laser scanning microscope (Leica Microsystems) using a HC PL APO CS2 100x/1.40 OIL objective.

Antibodies and dilutions used: 1/1000 Anti-CapH (Proteintech 11515), 1/1000 Anti-CapH2 (Sigma HPA067932), 1/1000 Anti-Top2A (Proteintech 66541), 1/2000 Goat Anti-Mouse IgG H&L (Alexa Fluor® 488) (Abcam, ab150113), 1/2000 Goat Anti-Rabbit IgG H&L (Alexa Fluor® 568) (Abcam, ab175471).

### DNA Fish

To measure chromosome size across different conditions, we performed DNA FISH on mitotic chromosomes as published before ^55^. FISH probes for Chr6 were ordered from Arbor. Mitotic cells were harvested after 1 hour release from G2 synchronization. Mitotic cells were spun down and resuspended in 5mL hypotonic buffer (75mM KCL). Cells were incubated for 20 min at 37°C. Prior to centrifugation a couple drops fixing solution (3:1 methanol:acetic acid) were added. Spun down cells were resuspended in fixation solution, repeating this step twice before cells were stored at −20°C. Fixed cells were dropped on a slide and dried before proceeding. Slides were treated with 100ug/mL RNAse in 2x SSC at 37°C for 1 hour. After slides were dehydrated through a series of 2min washes with 70%, 90% and 100% ethanol before air dried. Slides were denatured in prewarmed 70% formamide (brand) in 2x SSC for 2 min at 70°C. Following denaturation slides were once more dehydrated with ethanol washed and airdried. Hybridization mix (2x SSC, 50% formamide, 10% Dextran, 1% tween and 200 ng probe) were heated for 10 min at 70°C before snap-cooled on ice. Slides were incubated with hybridization mix overnight at 37°C. Next day slides were washed with 2x SSC + 0.1% tween for 30 min, 1x SSC + 0.1% tween for 30 min both at RT. Slides were mounted with Prolong diamond with DAPI (ThermoFisher Scientific, P36962) and imaged with Nikon Eclipse Ti microscope. Length measurements were done manually tracing DAPI in NIS-elements using the polylines tool.

### Hi-C

We used the Hi-C 3.0 protocol ^56^ for the collected cells during the time-courses. Cells were fixed with 1% formaldehyde (Fisher, BP531-25) in HBSS (Thermofisher, 14025134), before quenching with 125mM Glycine for 5 min RT following 15 min on ice. Cells were washed with PBS twice by spinning down 5min at 500xg, followed by additional crosslinking with 3mM Disuccinimidyl Glutarate (DSG) (ThermoFisher, 20593) in PBS for 40 min. Once more crosslinking was quenched with 400mM Glycine for 10 min at RT. Fixed cells were palleted, split for Hi-C and MC-3C, and flash frozen in liquid N2 for storage.

Fixed samples were lysed for 15 min on ice before digestion in 3.1 NEBuffer with DpnII and DdeI at 37°C overnight. Restriction enzymes were inactivated by 20 min incubation at 65°C. DNA overhangs generated by restriction digestion was filled in with biotin-14-dATP (LifeTech, 19524016) and 50 units Klenow DNA polymerase (NEB, M0210) for 4 hours at 23°C, followed by ligation with T4 ligase (Life Technologies, 15224090) at 16°C for 4 hours. Reverse crosslinking with proteinase K (ThermoFisher, 25530031) was performed at 65°C overnight. Next day DNA was isolated using SPRI beads (Beckman coulter, A63881), following DNA sonication and size selection with SPRI beads for 100-350bp fragments. Next, size selected fragments were end-repaired followed by streptavidin pull-down (MyONe Dynabeads C1, Invitrogen, 65001) to enrich for ligation products. On streptavidin beads A-tailing was performed with 15 units of Klenow DNA polymerase (3′–5′ exo-) (NEB, M0212), followed by NEB Adaptor ligation and USE enzyme digestion. Finally, libraries were amplified using i5 and i7 NEB primers following 1x SPRI beads cleanup for sequencing on illumina platform. Or libraries were amplified with xGEN Universal primers (IDT, 10028413) for the Ultima sequencing platform.

### Hi-C processing

Hi-C libraries were processed using distiller pipeline (v0.3.3 ref). Briefly, reads were mapped using bwa-mem to the hg38 reference genome in a single sided fashion. Subsequently, pairtools parsed aligned reads and classified them into pairwise interactions ^57^. Duplicates were removed and remaining pairs were binned in contact matrices in the cooler format ^58^. Normalization of matrices was performed at each resolution excluding first two diagonals with the interactive correction normalization ^59^. Other Hi-C data sets used from GEO: Hela GSM2745897, DT40 GSM2745843.

### Distance Decay - Insulation - Dots - Compartment

To analyze the average interaction probability or density we used the mapped pairs. Chromosomes were split by arm, each region selecting a single chromosome arm. Mapped pairs were binned in exponentially larger growing bins as the genomic distance increased. For density plot each bin was normalized by the total sum of all pairs. For interaction probability, each bin was divided by all possible interactions within each bin. For genome-wide analysis, autosomal chromosomes were first analyzed separately before averaging as genome-wide average.

Insulation tracks and identification of insulation boundaries were generated using cooltools (v0.5.4 ref) with the diamond insulation. To analyze interphase features at high resolution G2 libraries were merged providing a deep coverage interphase library. Insulation was run at 10kb resolution with a diamond size of 250 kb. Boundaries were identified with the skimage.filters.threshold.li function. Using pybbi pile-ups were generated centered and ranked on the strongest insulation point.

To generate a reference set of extrusion features (Dots) we pooled our G2 libraries to provide sufficient read depth. With the dots function in cooltools (v0.5.4) we looked at 10kb resolution to call significantly enriched interactions. Based on this set pile-ups were made. For quantification of local enrichment, the central pixels (3×3) were divided by the average of the outer corners.

Compartment strength analysis was performed with the cooltools (v0.5.4) saddle function. Initially eigenvector decomposition was performed per chromosome arm at 100kb prior to assigning A and B identity based on GC consent correlation with EV1. For compartment strength EV1 was digitized in 50 quantiles with an observed-over-expected heatmap divided over the quantiles based on the EV1. Finally, strength was calculated based on the strongest 20% of each compartment identity (AA+BB)/(AB+BA).

### Helical variation detection

To detect off-diagonal enrichment in mitotic Hi-C maps, we calculated the expected contact frequency using the cooltools (v0.5.4) expected function. Chromosomes were split by arm, and an expected profile was computed for each arm at 500 kb resolution to generate observed-over-expected (O/E) heatmaps. Based on density profiles (see above), we identified the largest peak using scipy.signal.find_peaks. To restrict the analysis to the enriched signal, we masked centromeric, telomeric, and long-range interactions, using a cutoff of twice the peak distance from the density profile, with a minimum of 5 Mb and a max of 18 Mb cutoff. This yielded a rectangular, banded O/E matrix for each arm.

PCA was performed on the covariance matrix of this O/E matrix, using scipy.sparse.linalg.eigsh to obtain the leading eigenvectors. In parallel, for each row of the O/E matrix we identified the position of the local maximum with numpy.argmax and converted its index to genomic distance (500 kb per bin). Because the signal is spread over multiple components, we calibrated the first three PCA scores to the argmax-derived distances by least-squares regression (numpy.linalg.lstsq), fitted only on rows where a maximum was detected. The fitted model was then applied to all bins to estimate the genomic distance of the enriched signal.

### MC-3C

Cells were fixed (see Hi-C) and stored in liquid nitrogen till further processing. Similar to Hi-C, cells were lysed for 15 min on ice, before overnight digestion in 3.1 NEBuffer with 400U DpnII at 37°C. Digestion enzyme was inactivated for 20 min at 65 °C. Biotin-Fill in was omitted and digested DNA was ligated with 50ul T4 ligase (Life Technologies, 15224090) at 16°C for 4 hours. Then ligated DNA was treated twice with 50ug Proteinase K (ThermoFisher, 25530031) at 65 °C overnight. Ligation Products were purified using 0.5x SPRI beads (Beckman coulter, A63881), followed by RNAse treatment (1 µl of 1 mg/ml) for 30 min at 37°C. Subsequent library preparation for Nanopore sequencing were done according to Nanopore protocols.

### MC-3C processing

Read were mapped to the hg38 genome assembly with minimap2 using the options: -x map-ont -p 0.01 -r 100 --no-long-join --secondary=no. To acquire high confident continuous C-walks, we filtered after mapping fragments with less than MQ60 and subsequently C-walks with gaps larger than 25 bps. For genome-wide distance decay plots we created pairs based on adjacent cis-fragments only and processed these further like HI-C distance decay (see above).

### Intermingling Analysis

For intermingling analysis C-walks were further filtered for C-walks only containing cis fragments. Subsequent we assigned the number of fragments per C-walk, identified the largest adjacent step within each C-walk. Around each anchor point of the largest step, boundaries for the domains of each side were assigned. Only C-walks with all remaining fragments within these boundaries were kept. Lastly for each C-walk the number of steps between the domains were counted and assigned to each C-walk. These filtered walks were used for genome-wide distance decay plots by creating pairwise interactions based adjacent fragments. Or C-walks were grouped in 1Mb bins by distance between the domain (largest step) and subdivided by those with one step between domain or more to plot the log2 ratio. For plotting the log2 ratio lines were smoothed with 3 bin sliding window.

For intermingling between or within helical turns, we split each arm based on the mean genomic distance the second diagonal was identified (see Helical variation detection). Each genomic bin was assigned as upper or lower region based on the position to the median signal. Domains within C-walks were assigned either upper or lower defined by their point mid. C-walks were then classified according to both domain assignments. Intermingling score was calculated as described above.

### Quantiles Helicity and coefficient of variation

Quantiles were calculated genome wide on the 60min Wildtype sample. To limit extreme values, bins in the 2.5^th^ and 97.5^th^ percentiles were used as cutoff, similar to bins with missing values. Remaining bins with values were divided in ten equal groups. Across timepoints and conditions quantile assignment for each bin was kept and imposed on each timepoint. For plotting the mean of each quantile group was calculated per timepoint. To limit the influence of small chromosome arms, wildtype only included chr1-chr14. For Degron cell lines chromosome arms: chr4_q, chr6_p, chr6_q, and chr7_q were omitted as they acquired translocation in one or more of the cell lines. For the coefficient of variation, per timepoint the across all 10 quantile means the standard deviation and mean was calculated to determine the coefficient of variation.

### Distance helicity to centromere and telomere analysis

GH38 centromere position were obtained from the UCSC database. For each bin with a quantiles assigned (see above) the midpoint was calculated. From the midpoint distance to the centromere or telomere was calculated, before averaging within each group. To normalize chromosome size, relative distance was represented as a percentage between telomere and centromere for each bin, finally average each quantile group.

### Quantification efficiency mitotic entry

Cells were fixed in 2% PFA, washed 3x with PBS before cyto-spun on coverslips. Coverslips were mounted and stained with Prolong diamond with DAPI (ThermoFisher Scientific, P36962). Cells were imaged with Nikon Eclipse Ti microscope and classified by DNA morphology.

### Correlation Helicity and interphase features

Position of the second diagonal was determined at 500kb bin resolution (see above). Eigenvector decomposition was performed per chromosome arm at 500kb using cooltools eigs.cis functions. For GC content biofram.frac_gc calculated GC content per 500kb bin. Insulation boundaries were initially determined at 10kb, assigned boundaries were counted with an overlapping 10MB window. Dataframes were merged on the midpoint for each bin.

## Data availability

The datasets generated in this publication have been deposited in the NCBI GEO and accession number(s) will soon be available. All other data supporting the findings of this study are available from the corresponding author on reasonable request.

## Code availability

Open2C scripts and notebooks used in this study are publicly available in GitHub: https://github.com/open2c, https://github.com/dekkerlab/Mitotic_helicity_intermingling.

## Acknowledgements

We thank members of the Dekker labs for helpful discussions and advice. We thank Allana Schooley assisting with mitotic chromosome spreads.

## Author contributions

B.D. and J.D. conceived the project. B.D. and Y.Z. performed imaging experiments. B.D. and L.Y. performed genomic experiments. B.D. and J.D. analyzed data. B.D. and J.D. wrote the manuscript.

## Extended Data Figures

**Extended Data Fig 1:**
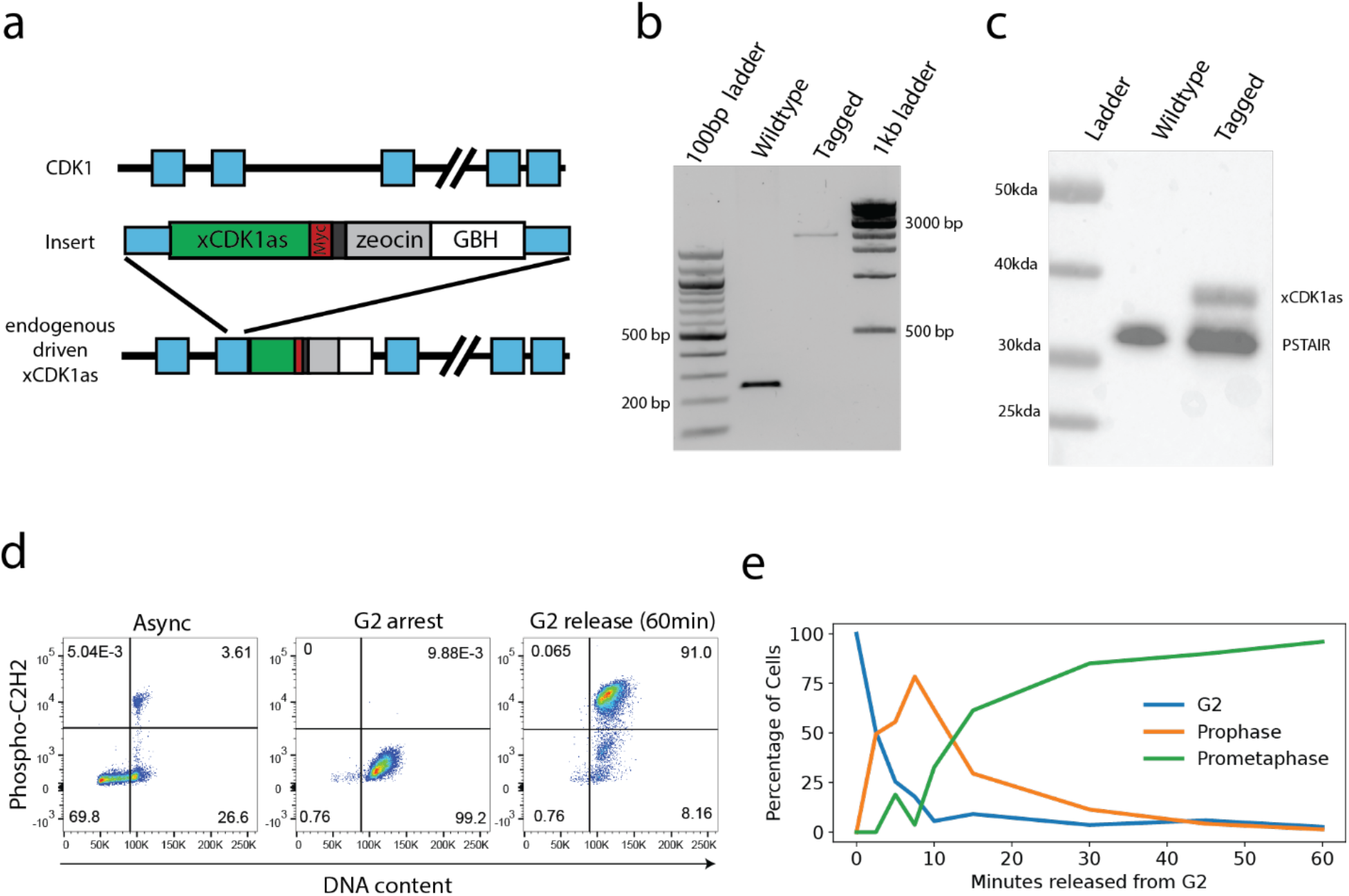
Establishing xCDK1as constructed in Hap1 cells. **a**, Illustration of the CRISPR strategy to tag xCDK1as at exon 2 of the endogenous CDK1 gene, keeping expression under the endogenous promoter. **b**, Gel electrophoresis of PCR around the CRISPR targeted locus. Wildtype PCR band at 250bp without the insertion, tagged have a homozygous integration at 2100 bp. **c**, Western blot to confirm expression of the xCDK1as. Western blot was probed for the conserved CDK motive PSTAIRE. With the myc tag xCDK1as runs higher than other CDK’s, indicating positive expression of our construct. **d**, Flow cytometry data based on synchronized Hap1 CDK1as cells. Cells were stained for DAPI (DNA content) and mitotic specific phosphorylation (phosphor-C2H2). **e**, Quantification of Mitotic stages after 1NM-PP1 release based on DAPI stained cells.

**Extended Data Fig 2:**
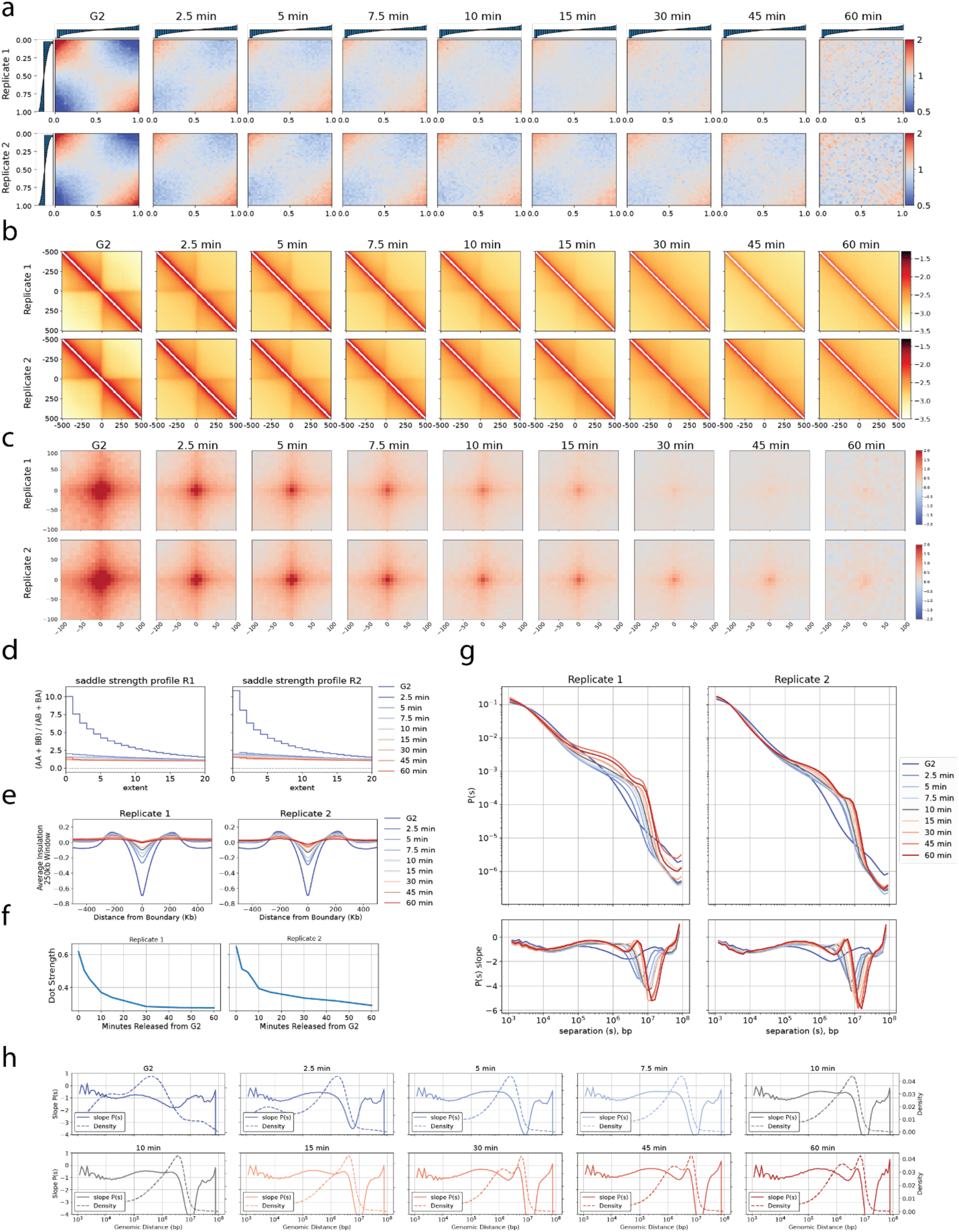
Consistent changes in chromosome architecture by Hi-C across replicates. **a,** Compartment interactions by saddle plots across replicates. Compartments were identified based on their own EV1 in each G2 timepoint (binned at 100kb). Heatmaps show the average interaction frequency that is distance-normalized between bins based on EV1. Replicate 1 shown for comparison, also shown in Fig 1. **b**, Average insulation profile around boundaries. Insulation boundaries were determined for each replicate in their own G2. Replicate 1 shown for comparison, also shown in Fig 1. **c**, Distance-normalized Pile up for dots. Dots were called at 10kb on merged G2 libraries to achieve higher resolution. Replicate 1 shown for comparison, also shown in Fig 1. **d**, Quantification of compartmentalization defined by saddle plots. Quantification is based on saddles in Extended data fig 2a, where (AA+BB)/ (AB+BA) = saddle strength. **e**, Quantification of boundary strength. Quantification is based on insulation in Extended data fig 2b. **f**, Quantification of Dot strength. Quantification is based on insulation in Extended data fig 2c. Strength of the dot was calculated by the average score of a 3×3 block in each corner vs a 3×3 block in the center. **g**, Quantification of Hi-C interactions frequency heatmaps genome-wide by calculating the contact frequency *P* vs genomic distance *s*. Replicate 1 shown for comparison, also shown in Fig 1. **h**, Overlap between the slope in the P(s) and density plots both generate from pair-wise interactions across the time-course for Replicate 1.

**Extended Data Fig 3:**
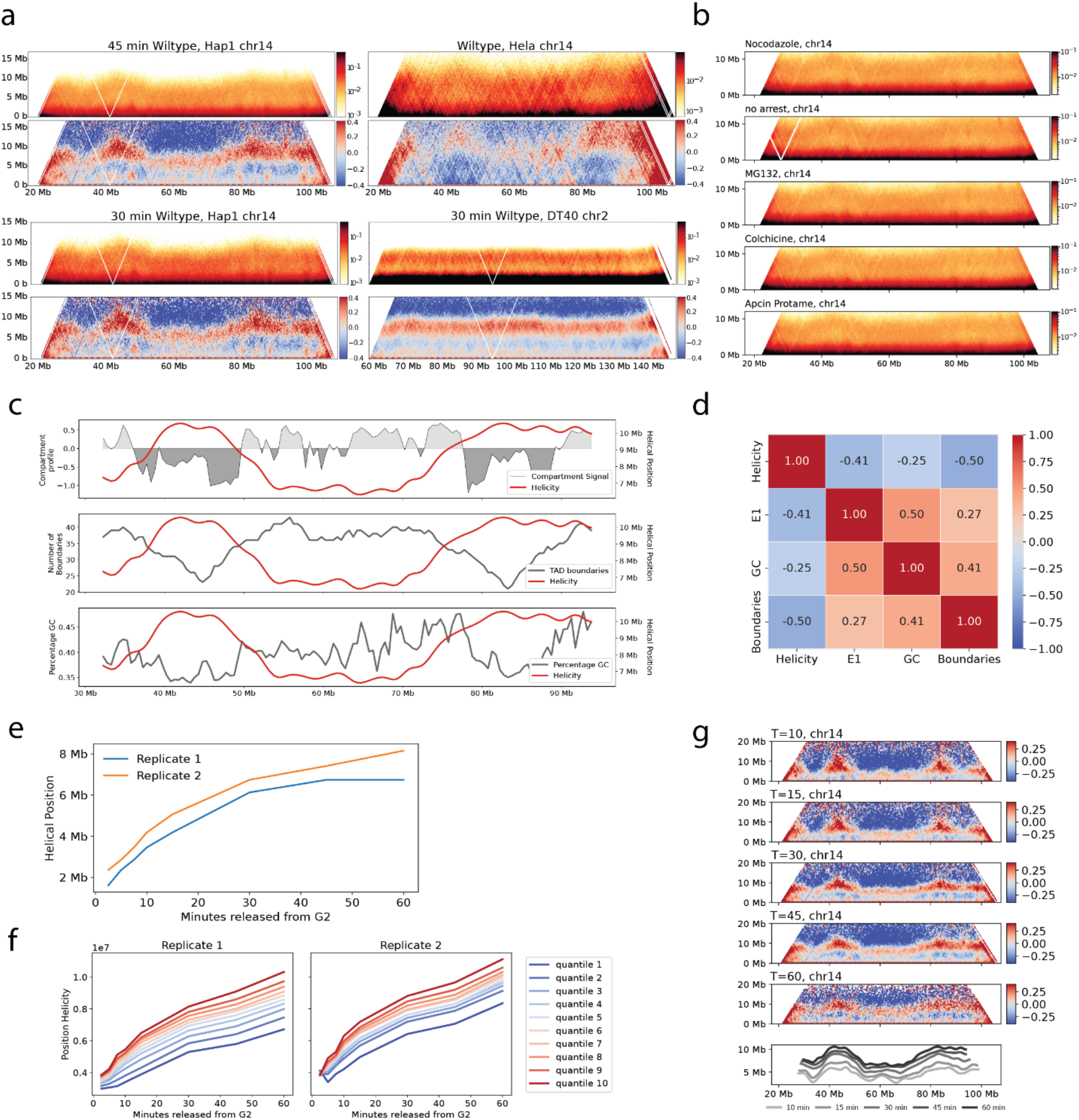
Helical variation correlates with interphase structures. **a**, Hi-C interactions heatmaps for chromosome arm 14q comparing Hap1-xCDK1as cells with previous published Hela data. With the Observed over expected interactions heatmaps below. Second comparison is Hap1-xCDK1as with published DT40-xCDK1as cells, here we compare arms of similar length, chr14 vs chr2. Observed over expected heatmaps below. **b**, Hi-C interactions heatmaps for chromosome arm 14q with Hap1-xCDK1as cells released for 60 minutes from G2 in the absence or presence of different mitotic inhibitors. From top to bottom: Nocodazole, no inhibitor, MG132, Colchinine, Apcin and Protame. **c**, Comparison between the position of the second diagonal (red) and interphase features (gray) for chromosome 14. Top row: compares second diagonal distance to compartment signal identified in G2 at 100 kb, A compartments in light gray, B compartments in dark gray. Middle row: compares second diagonal position (red) with the number of insulation boundaries (gray). Insulation boundaries were called in G2. A 5 Mb sliding window approach summed the number of boundaries to correlate with the second diagonal. Bottom row: compares second diagonal position (red) with GC content per 100 kb bins (gray). **d**, Pearson correlation genome wide between the regional position in second diagonal (marked as helicity) and compartments (E1), percentage GC content (GC), and number of insulation boundaries (Boundaries). **e**, Second diagonal position genome-wide across time courses for each replicate. Second diagonal position was identified by the peak in density plots. **f**, Tracing of the average second diagonal position for each quantiles across time courses. Quantiles were determined by T=60 for each replicate independent. Lowest scores were ranked in quantiles 1 (blue), highest scores were ranked in quantiles 10 (red). **g**, Observed over expected iteration maps based on Hi-C data for the time course. O/E heatmaps were used to determine second diagonal position, plotted below for chromosome arm 14q.

**Extended Data Figure 4:**
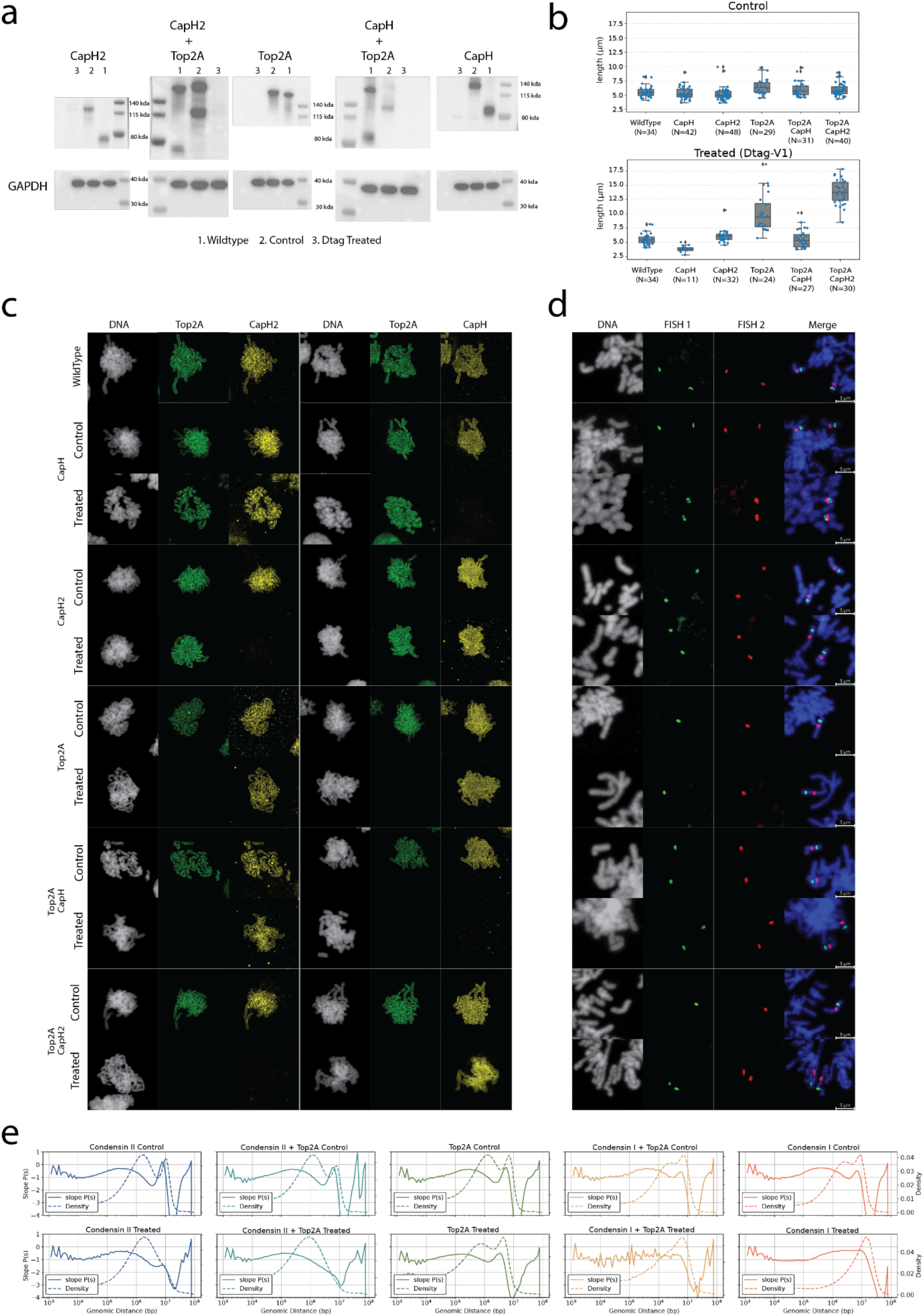
Characteristics of Degron lines by Immunofluorescence imaging and DNA FISH. **a**, Western blot for each degron condition at prometaphase after G2 induced degradation. 1. Wildtype cell line, 2. Tagged control cell line 3. Dtag treated cell lines **b**, Chromosome length measurements across conditions. Top row: control cell lines. Bottom row: Dtag treated cell lines **c**, Representative confocal microscopy images of prometaphase chromosomes (T=60min) for control and Dtag treated cells. Top indicates targeted protein for imaging. Right side annotates cell lines and treatment. **d**, Representative confocal microscopy DNA FISH images of prometaphase chromosomes (T=60 min) for two regions on chromosome 6. **e**, Overlay of density plot and P(s) derivative plot as a function of genomic distance. Derivative represented in the solid line, density plot as dashed line. Top row are control cell lines, bottom row are degron induced (treated) cells.

**Extended data Figure 5:**
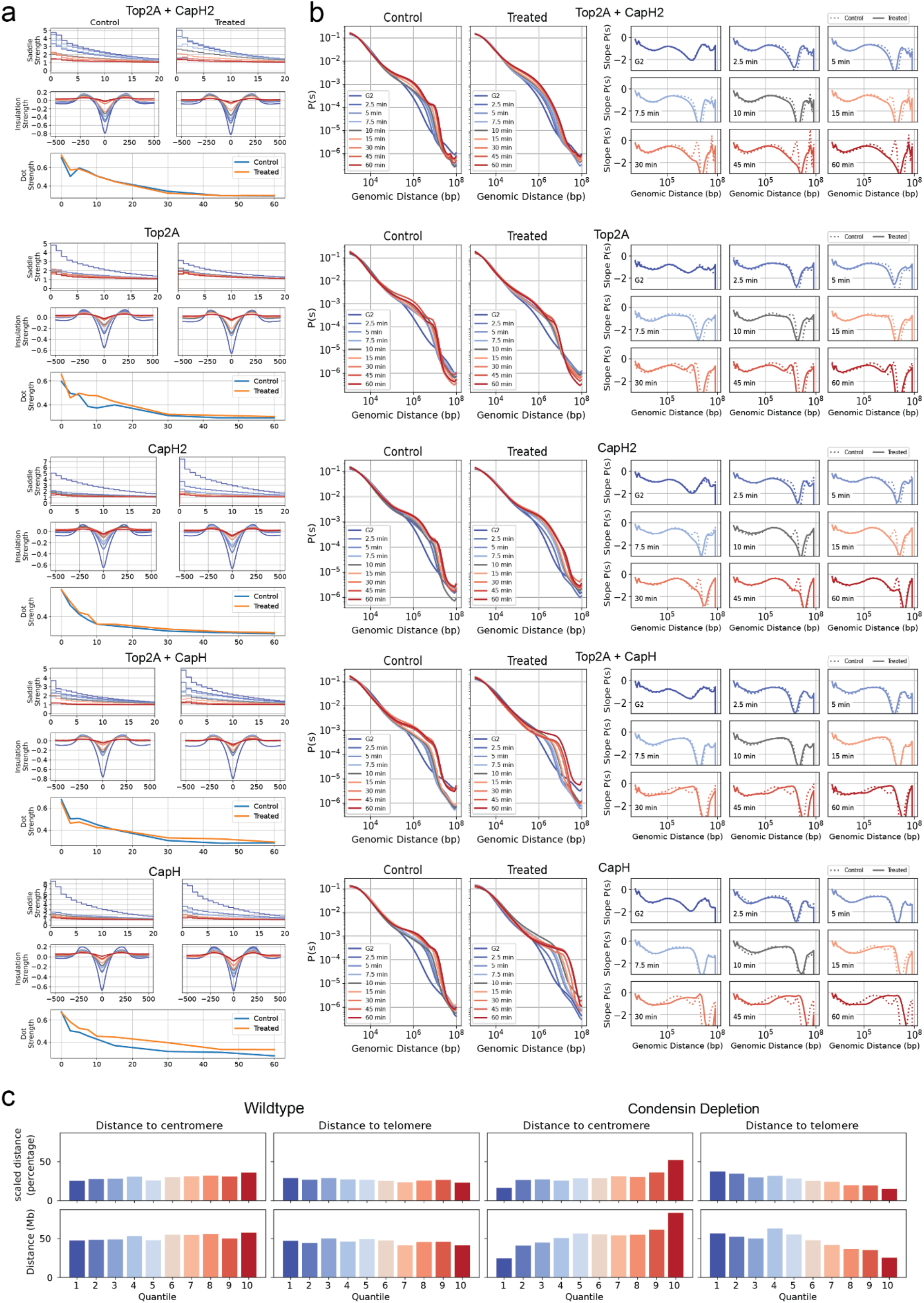
Quantification of Hi-C features in Degron cell lines. **a**, Quantification of saddle strength (top row: control left, treated right), quantification of insulation score (middel row: control left, treated right) and dot strength (bottom row, blue-control, orange-treated). **b**, Quantification of interaction frequency *P* as a function of genomic distance *s* for each degron cell line. Control plotted on the left, treated on the right. Derivative for each timepoint plotted individually. Dashed – control, solid – treated **c**, Average distance for each quantile to the centromere or telomere. Upper plot distances were scaled per chromosome arm. Lower plot, the average true genomic distance was calculated. Left are wildtype quantiles, right are Condensin I depletion quantiles.

**Extended data figure 6:**
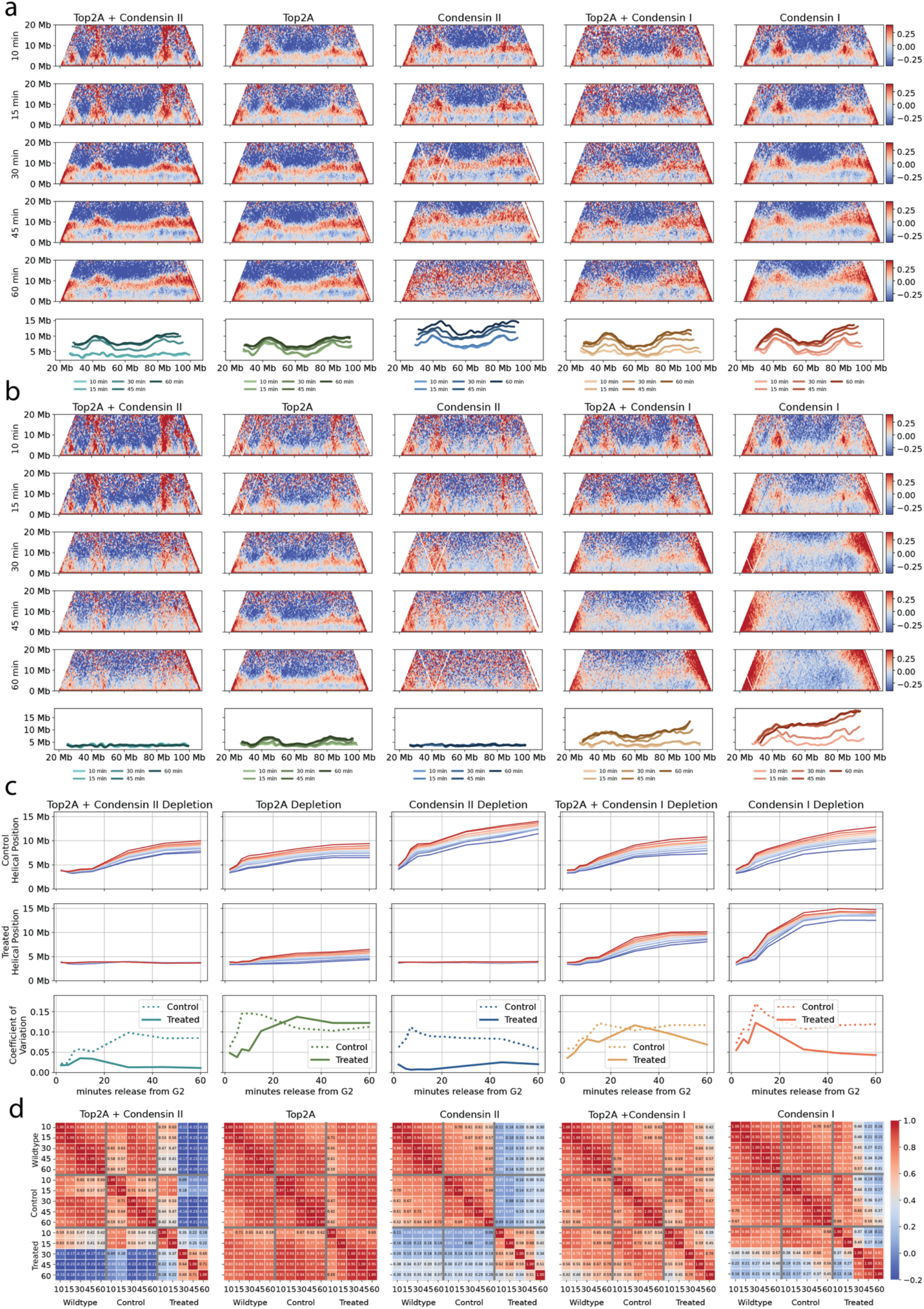
Characteristics of Helical variation in Degron lines. **a**, Observed over expected interactions heatmaps and quantified second diagonal signal for control cell lines. First 5 rows are O/E heatmap timepoints, from top to bottom: 10 min, 15min, 30min, 45min, 60min. bottom plot: quantification of the second diagonal signal extract from each O/E interaction heatmap at each timepoint. **b**, Observed over expected interactions heatmaps and quantified second diagonal signal for Dtag treated cell lines. First 5 rows are O/E heatmap timepoints, from top to bottom: 10 min, 15min, 30min, 45min, 60min. bottom plot: quantification of the second diagonal signal extract from each O/E interaction heatmap at each timepoint. **c**, Top: Quantiles of the second diagonal plotted as a function of time during mitotic entry for each control cell lines. Middle: Quantiles of the second diagonal plotted as a function of time during mitotic entry for each degron treated cell line. Bottom: Coefficient of variance for the quantiles as function of time during mitotic entry. **d**, Spearman correlation between second diagonal quantified signal across conditions and timepoints including control cell lines.

**Extended Data Figure 7:**
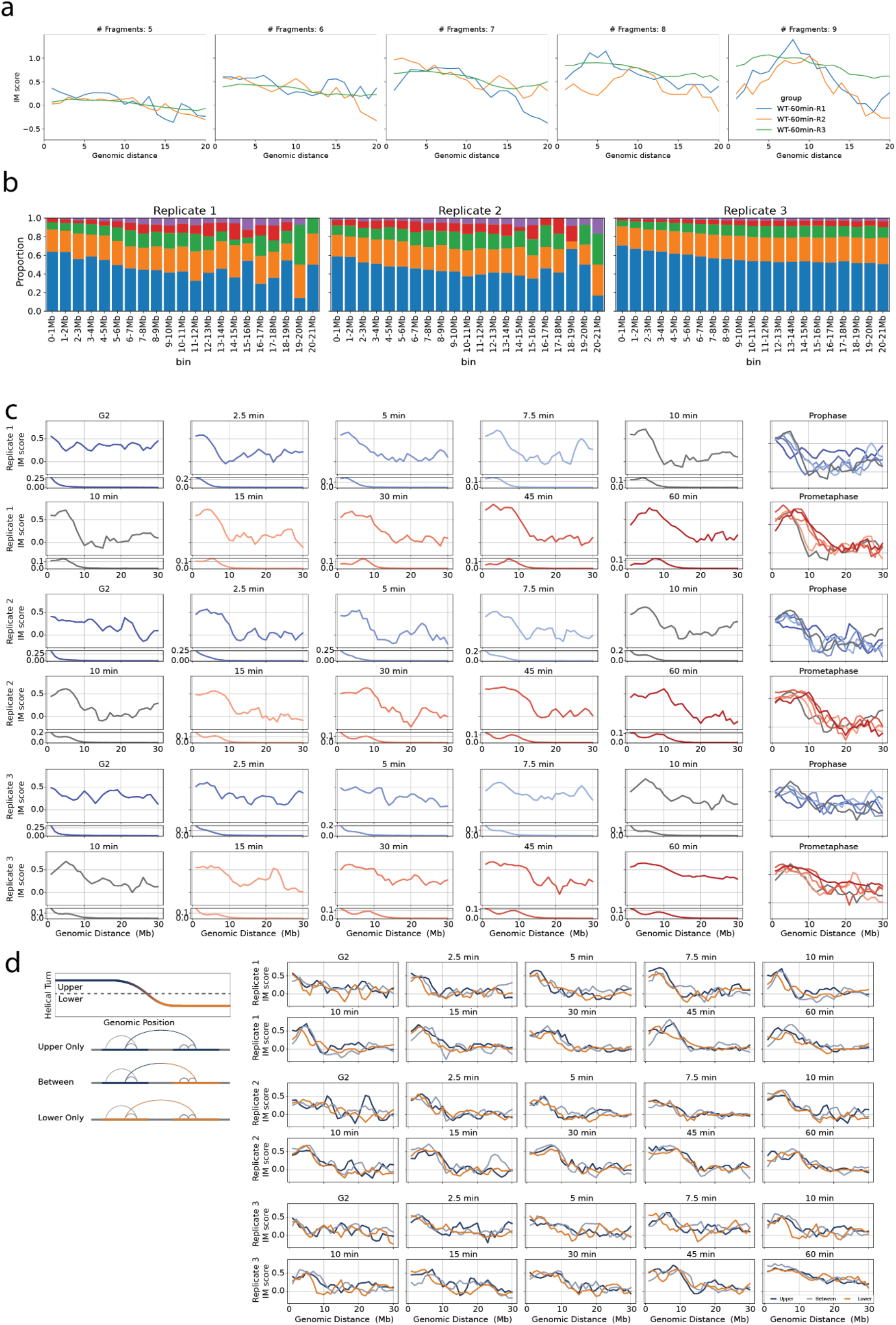
Intermingling normalization across different C-walks. **a**, Intermingling score as function of genomic distance across T=60 min Wildtype replicates, split by number of fragments in each C-walk. **b**, Fragment distribution for each genomic bin across three T=60 Wildtype replicates. **c**, Average intermingling score plotted as function of genomic distance for three wildtype replicate time courses. Each timepoint is plotted individually with C-walk distribution plotted below as density plot. **d**, Illustration as depicting difference in helical turn, splitting cwalks in upper (only blue domains), between (blue and orange domains), and lower (only orange domains). Intermingling score plotted as function of genomic distance for each group across all wildtype timepoints.

**Extended Data Figure 8:**
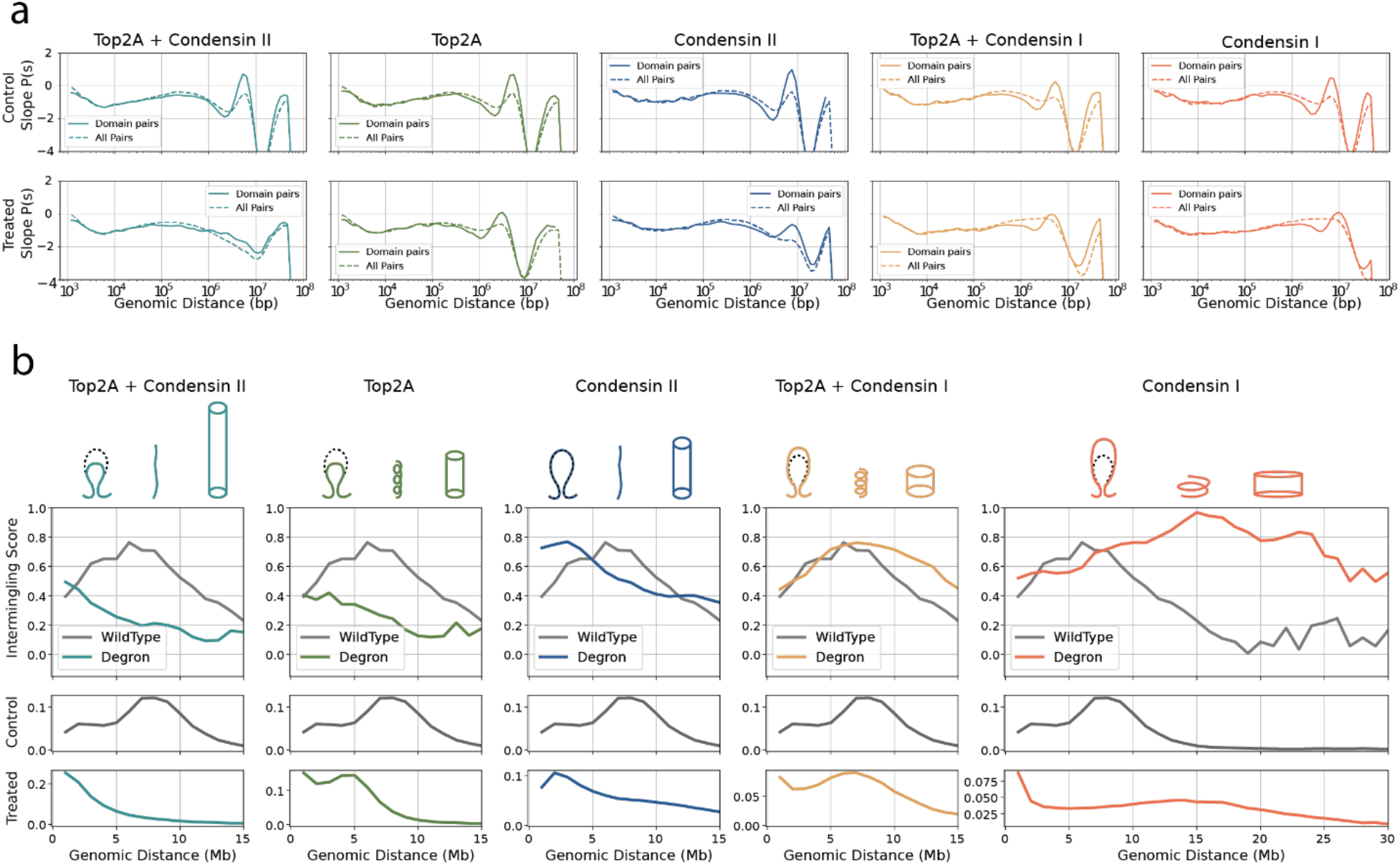
Two step pathway establish chromatin intermingling. **a**, P(s) derivative from C-walks degron induced cell lines. Solid lines are pairs within domain walks only, dashed lines are pairs within all cwalks. Top row: control cell lines. Bottom row: Treated cell lines. **b**, Top: Intermingling scores as function of genomic distance for each degron treated cell lines. Bottom: Density plots for domain walks. Gray: Wildtype, colored: Degron treated

