## Supplemental Figures for "Condensin I preserves the linear order of human mitotic chromosomes by restraining condensin II and topoisomerase IIα"

### Supplementary Figures

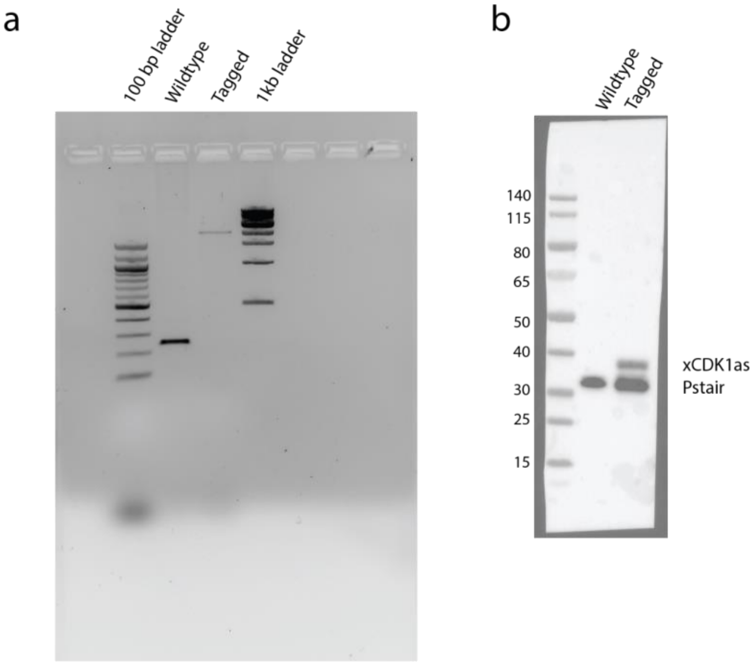


**Supplementary Fig. 1:** Western blot and PCR electrophoresis for CDK1as clone conformation. **a**, PCR gel electrophoresis for CDK1 locus. **b**, Western blot for CDK motif PSTAIR.

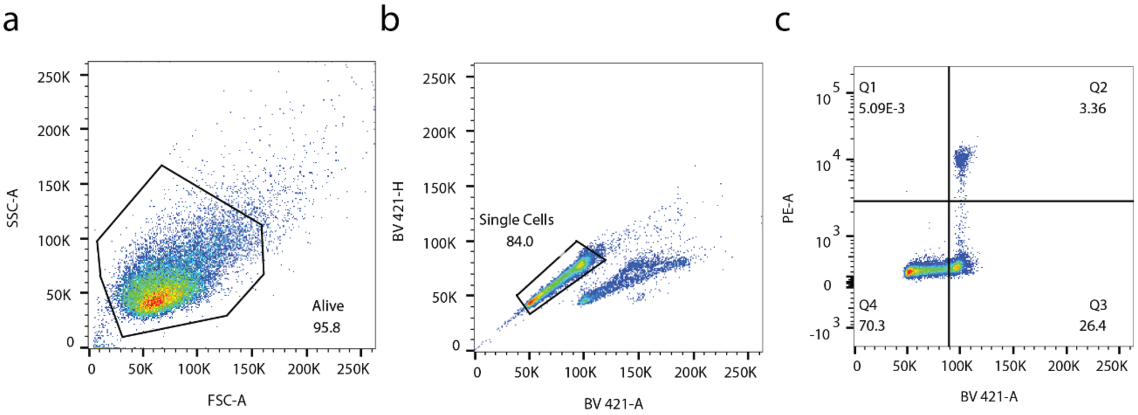


**Supplementary Fig. 2:** Enrichment of mitotic Hap1 CDK1as cells by flow cytometry sorting. **a**, Asynchronous Hap1 CDk1as wild-type (non-fluorescent) cells gated by size and granularity gating (FSC/SSC) for alive population. **b**, Alive population further gated on BV-421-Area vs BV-421-Height to select singlets. **c**, Singlets were plotted PE-area (C2H2-phospho AB) vs BV-421 area (Hoechst, DNA) to determine cell cycle populations.

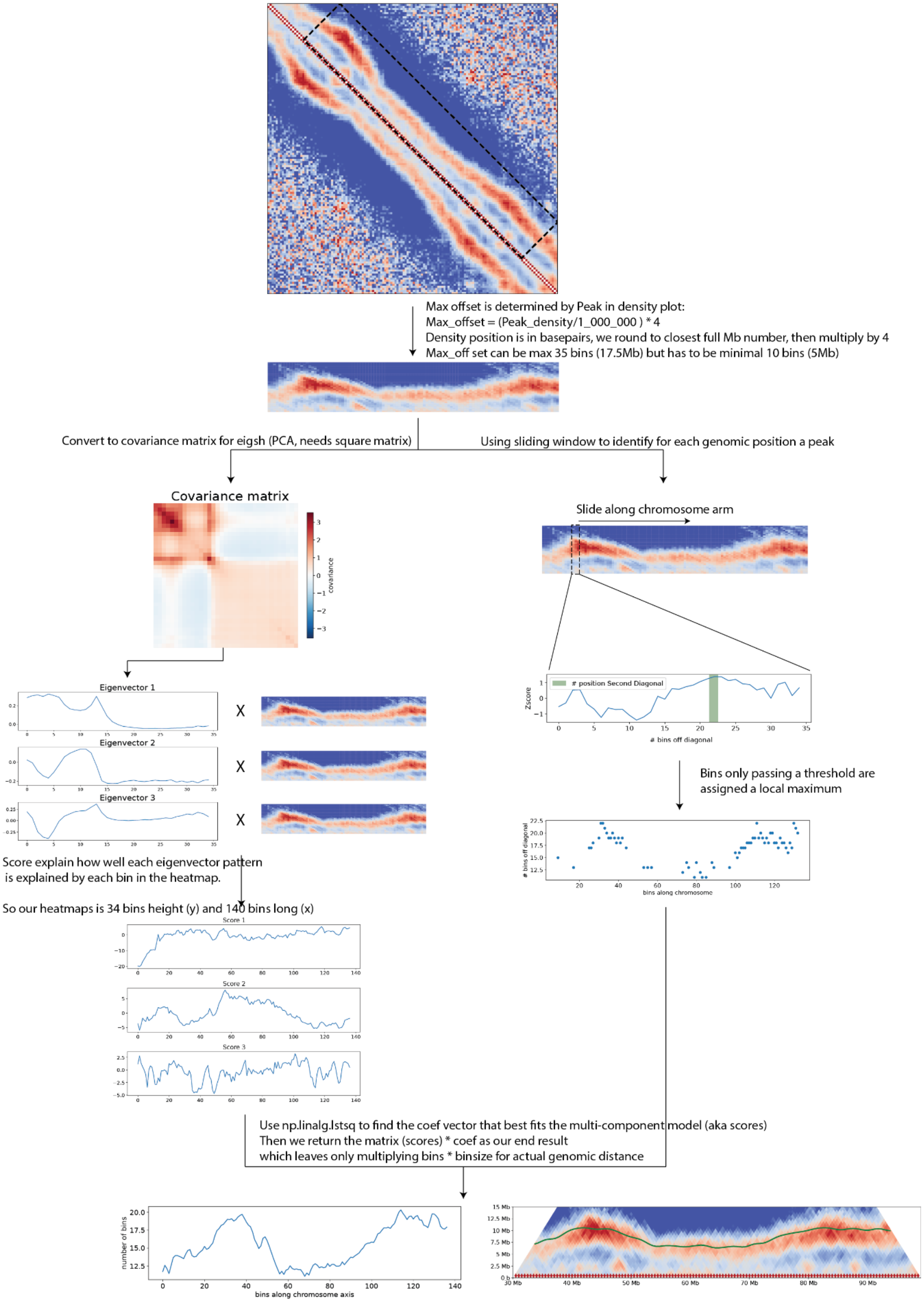

Max offset is determined by Peak in density plot:
Max_offset = (Peak_density/1_000_000 ) * 4
Density position is in basepairs, we round to closest full Mb number, then multiply by 4
Max_off set can be max 35 bins (17.5Mb) but has to be minimal 10 bins (5Mb)
Convert to covariance matrix for eigsh (PCA, needs square matrix)
Using sliding window to identify for each genomic position a peak
Covariance matrix
3 2 1 0 −1 −2 −3
covariance
Eigenvector 1
0.2 0.0
0 5 10 15 20 25 30 35
X
Eigenvector 2
0.0 −0.2
0 5 10 15 20 25 30 35
X
Eigenvector 3
0.25 0.00 −0.25
0 5 10 15 20 25 30 35
X
Score explain how well each eigenvector pattern
is explained by each bin in the heatmap.
So our heatmaps is 34 bins height (y) and 140 bins long (x)
Score 1
0 −10 −20
0 20 40 60 80 100 120 140
Score 2
5 0 −5
0 20 40 60 80 100 120 140
Score 3
2.5 0.0 −2.5 −5.0
0 20 40 60 80 100 120 140
Slide along chromosome arm
### position Second Diagonal
Zscore
1 0 −1
0 5 10 15 20 25 30 35
### bins off diagonal
Bins only passing a threshold are
assigned a local maximum
### bins off diagonal
22.5 20.0 17.5 15.0 12.5
20 40 60 80 100 120
bins along chromosome
Use np.linalg.lstsq to find the coef vector that best fits the multi-component model (aka scores)
Then we return the matrix (scores) * coef as our end result
which leaves only multiplying bins * binsize for actual genomic distance
number of bins
20.0 17.5 15.0 12.5
0 20 40 60 80 100 120 140
bins along chromosome axis
15 Mb 12.5 Mb 10 Mb 7.5 Mb 5 Mb 2.5 Mb 0 b
30 Mb 40 Mb 50 Mb 60 Mb 70 Mb 80 Mb 90 Mb

**Supplementary Fig. 3:** Identification of helical turn across chromosome arms. The workflow illustrates the observed over expected heatmap by chromosome arm is limited based on the peak in density. The limited heatmap is converted in a covariance matrix for eigena decomposition. First three eigen vectors are multiplied with the sliced matrix to obtain a score. In parallel with a sliding window for each bin along the chromosome arm local maximum is determined to provide distance to the eigen scores. We estimated distance via least-squares regression.

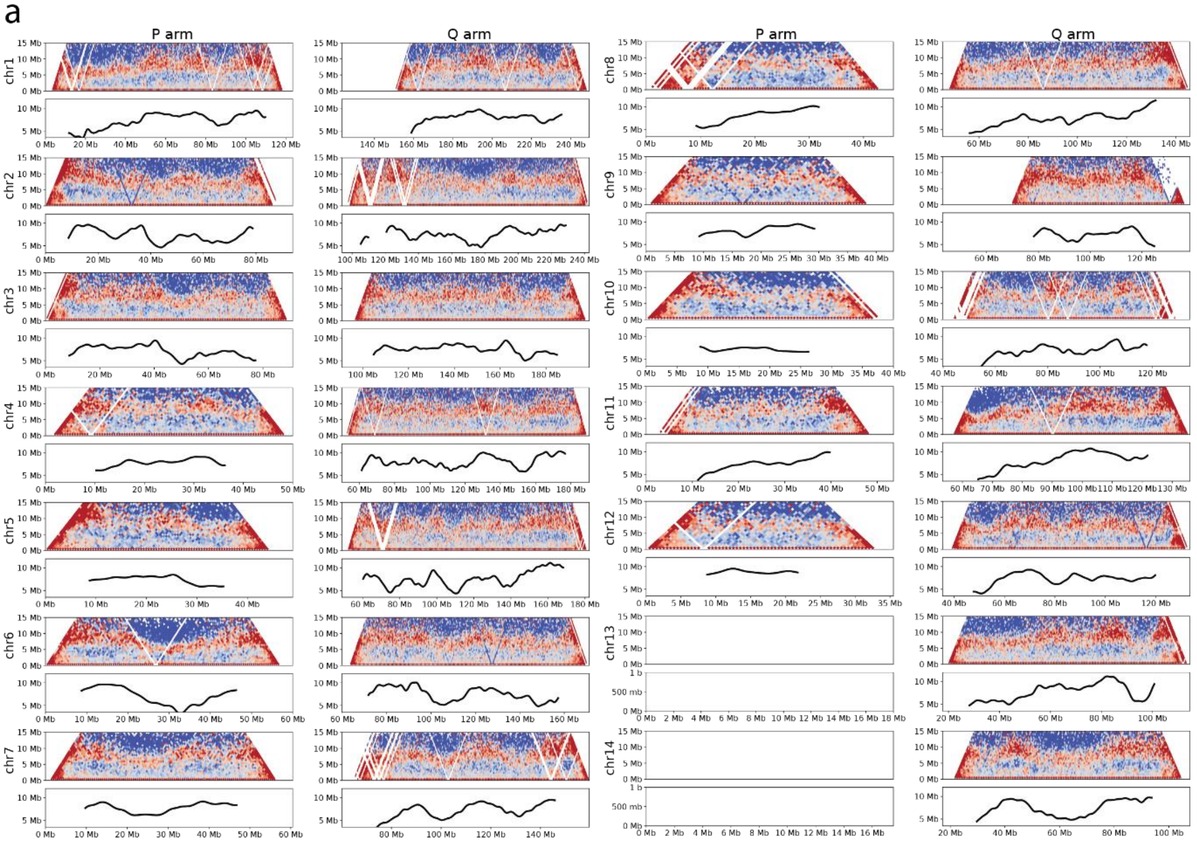


**Supplementary Fig. 4:** Tracks for helical turn along with log2(obs/exp) heatmaps for each chromosome arm.

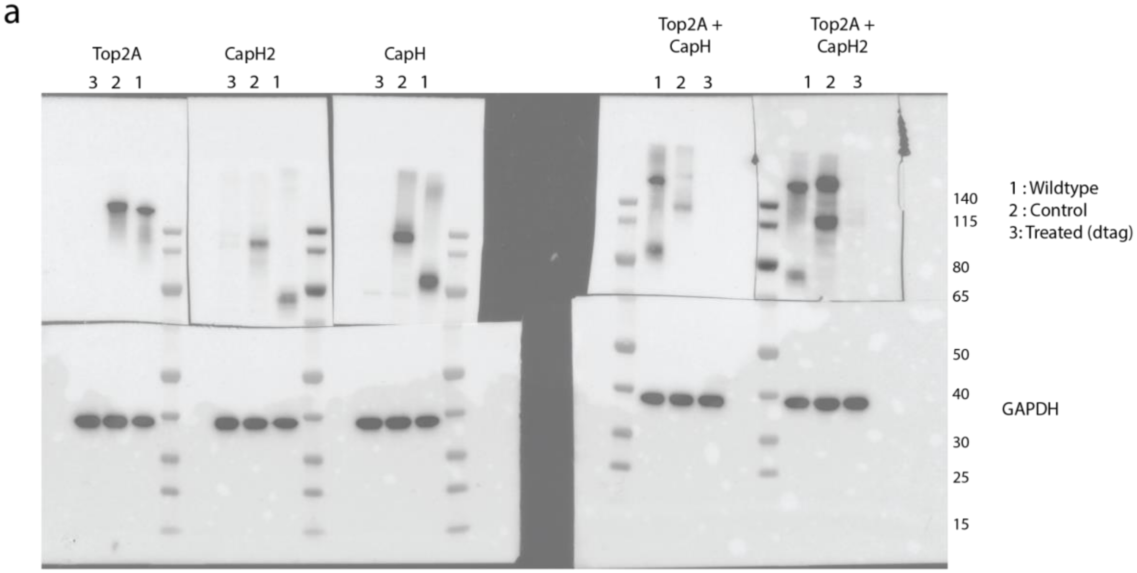


**Supplementary Fig. 5:** Western blot for tagging Dtag cell lines and degradation conformation. **a**, Western blot for each Dtag tagged cell line including treated cell line to confirm degradation upon induction.

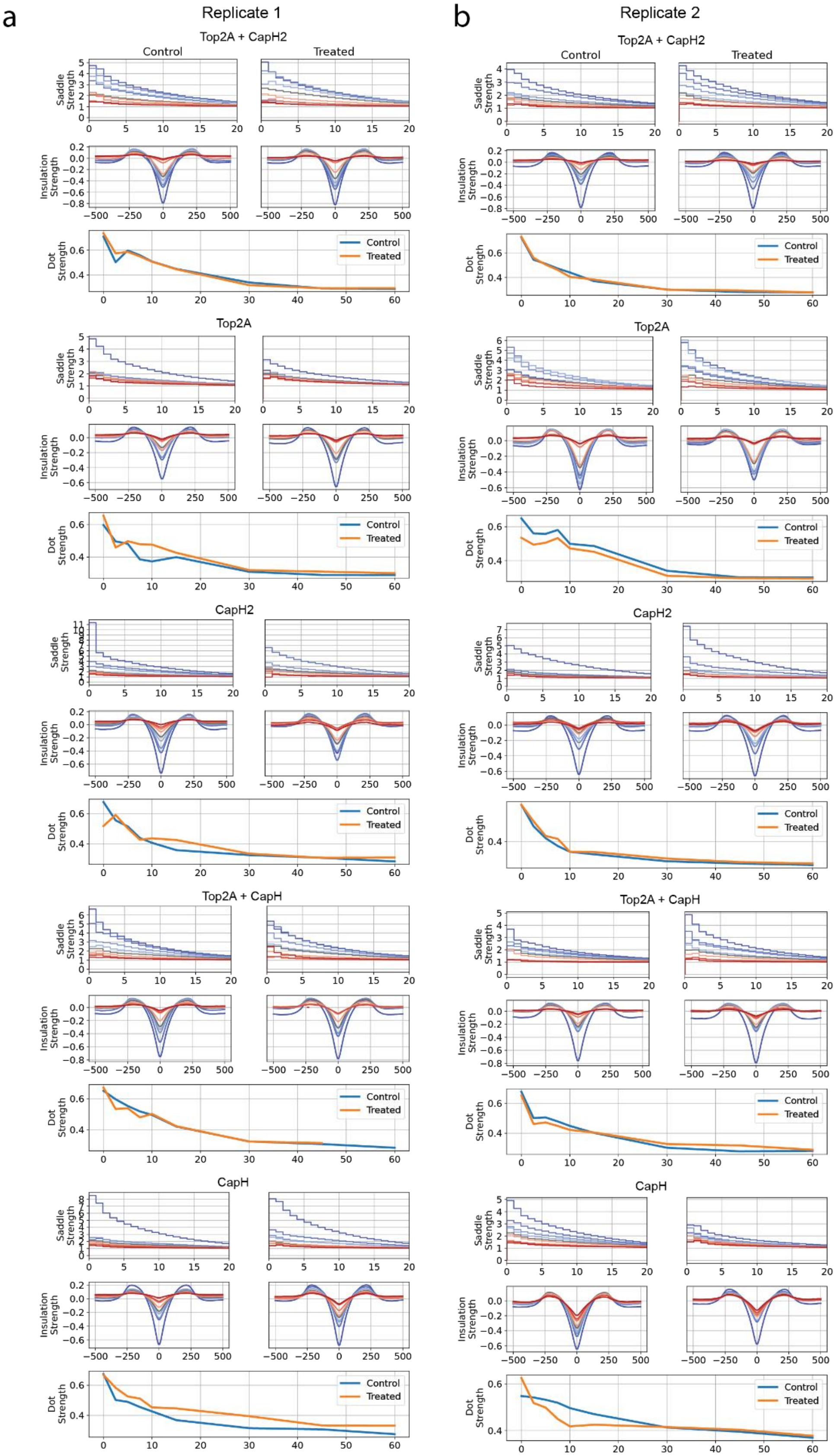

a
Replicate 1
Top2A + CapH2
Control
Treated
Saddle Strength
Insulation Strength
Dot Strength
Control
Treated
Top2A
Saddle Strength
Insulation Strength
Dot Strength
Control
Treated
CapH2
Saddle Strength
Insulation Strength
Dot Strength
Control
Treated
Top2A + CapH
Saddle Strength
Insulation Strength
Dot Strength
Control
Treated
CapH
Saddle Strength
Insulation Strength
Dot Strength
Control
Treated
b
Replicate 2
Top2A + CapH2
Control
Treated
Saddle Strength
Insulation Strength
Dot Strength
Control
Treated
Top2A
Saddle Strength
Insulation Strength
Dot Strength
Control
Treated
CapH2
Saddle Strength
Insulation Strength
Dot Strength
Control
Treated
Top2A + CapH
Saddle Strength
Insulation Strength
Dot Strength
Control
Treated
CapH
Saddle Strength
Insulation Strength
Dot Strength
Control
Treated

**Supplementary Fig. 6:** Loss of interphase features in degron cell lines. **a**, Replicate 1 for each degron cell line, split by control (left) and treated (right) for saddle strength (top), insulation score (middle), and Dot strength (bottom). **b**, Replicate 2 for each degron cell line, split by control (left) and treated (right) for saddle strength (top), insulation score (middle), and Dot strength (bottom).

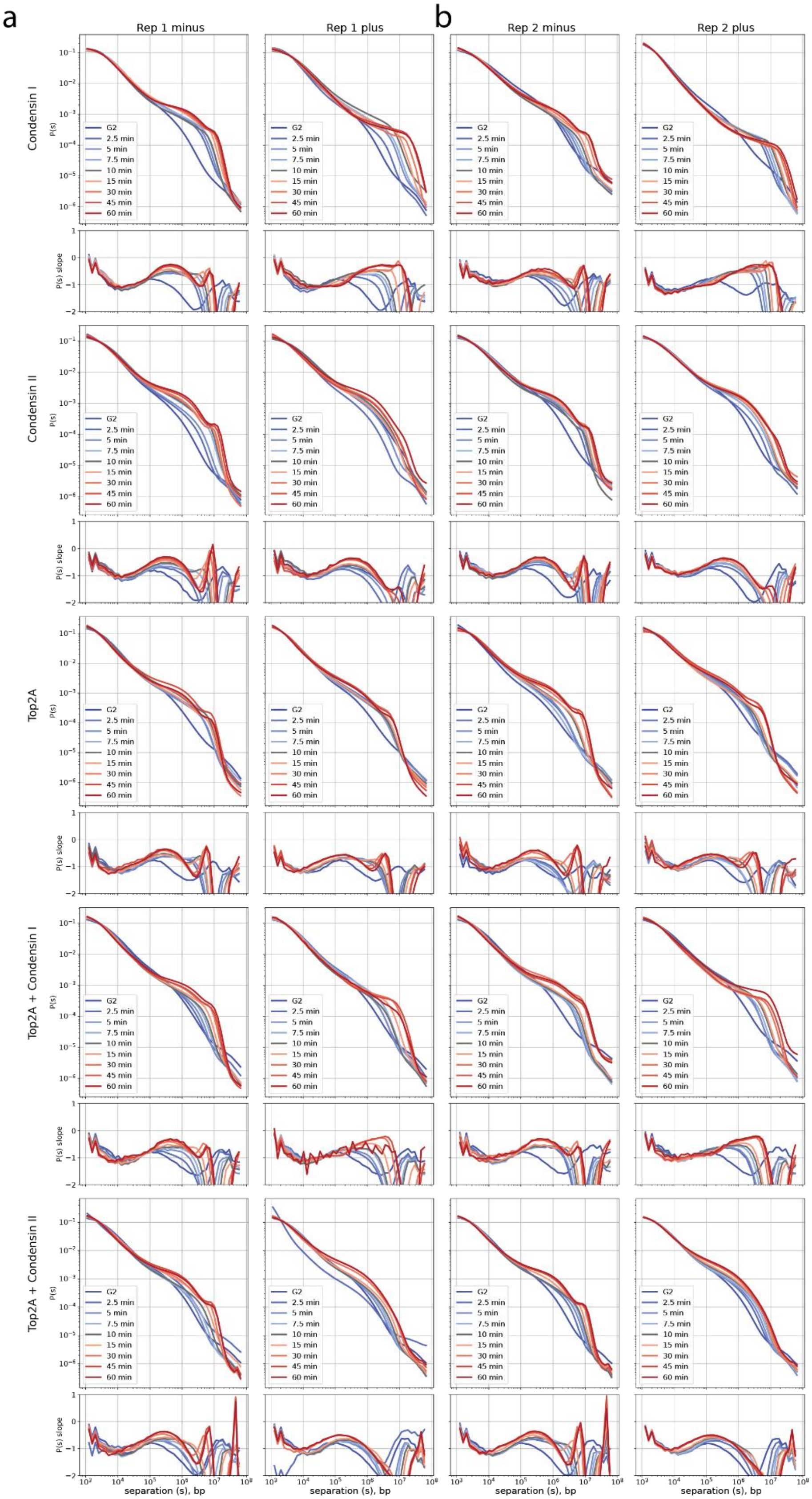

a
b
Rep 1 minus
Rep 1 plus
Rep 2 minus
Rep 2 plus
Condensin I
Condensin II
Top2A
Top2A + Condensin I
Top2A + Condensin II
P(s)
$10^{-1}$
$10^{-2}$
$10^{-3}$
$10^{-4}$
$10^{-5}$
$10^{-6}$
G2
2.5 min
5 min
7.5 min
10 min
15 min
30 min
45 min
60 min
P(s) slope
1
0
−1
−2
$10^3$
$10^4$
$10^5$
$10^6$
$10^7$
$10^8$
separation (s), bp

**Supplementary Fig. 7:** Progression of changes in Hi-C interaction frequency. **a,** Replicate 1 quantification of Hi-C interactions frequency heatmaps genome-wide by calculating the contact frequency $P$ vs genomic distance $s$. Control (left), Treated (right). **b,** Replicate 2 quantification of Hi-C interactions frequency heatmaps genome-wide by calculating the contact frequency $P$ vs genomic distance $s$. Control (left), Treated (right).

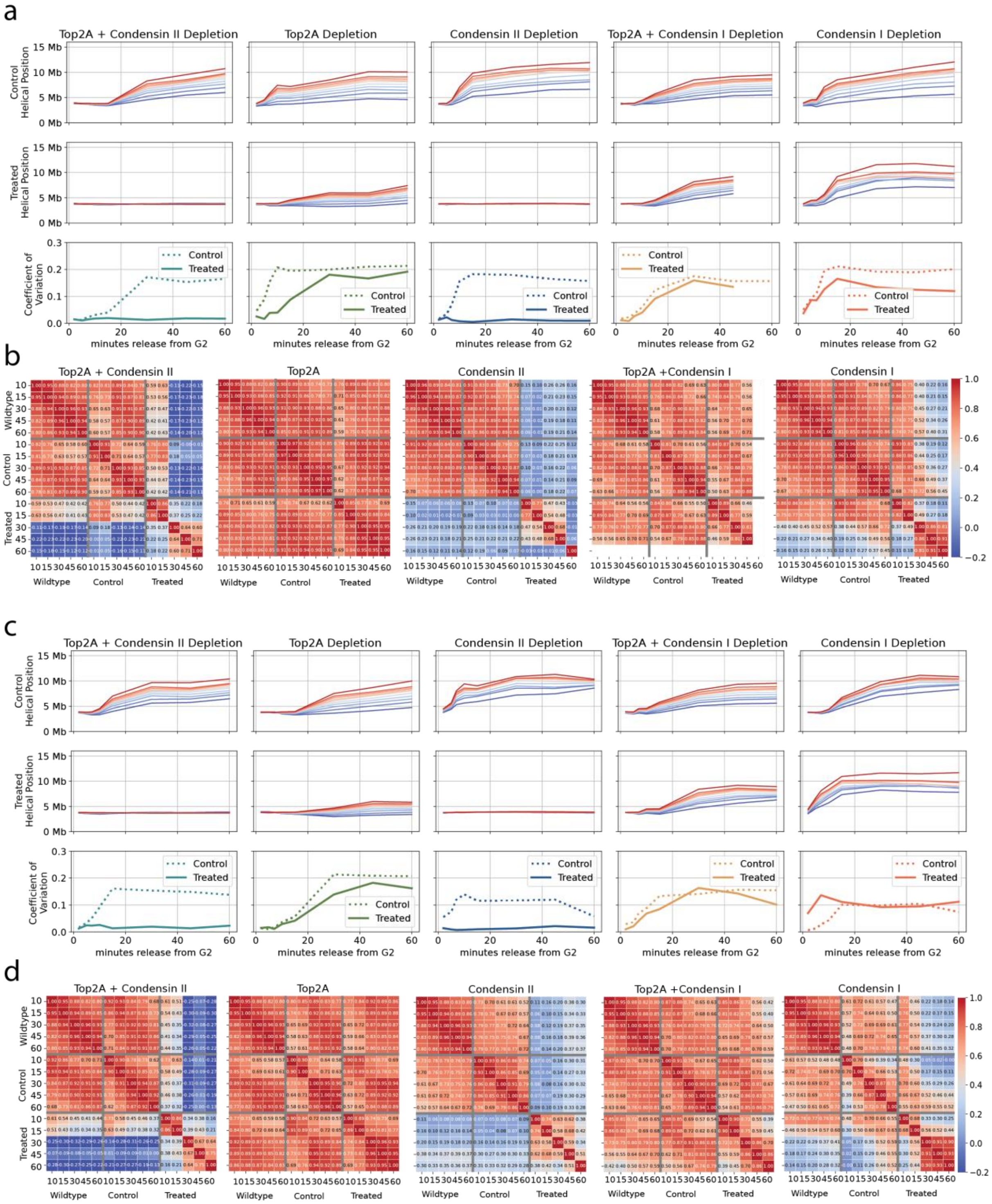

a
Top2A + Condensin II Depletion
Top2A Depletion
Condensin II Depletion
Top2A + Condensin I Depletion
Condensin I Depletion
Control Helical Position
15 Mb
10 Mb
5 Mb
0 Mb
Treated Helical Position
15 Mb
10 Mb
5 Mb
0 Mb
Coefficient of Variation
0.3
0.2
0.1
0.0
Control
Treated
0 20 40 60
minutes release from G2
b
Top2A + Condensin II
Top2A
Condensin II
Top2A +Condensin I
Condensin I
Wildtype 10 15 30 45 60
Control 10 15 30 45 60
Treated 10 15 30 45 60
1.0
0.8
0.6
0.4
0.2
0.0
−0.2
c
Top2A + Condensin II Depletion
Top2A Depletion
Condensin II Depletion
Top2A + Condensin I Depletion
Condensin I Depletion
Control Helical Position
15 Mb
10 Mb
5 Mb
0 Mb
Treated Helical Position
15 Mb
10 Mb
5 Mb
0 Mb
Coefficient of Variation
0.3
0.2
0.1
0.0
Control
Treated
0 20 40 60
minutes release from G2
d
Top2A + Condensin II
Top2A
Condensin II
Top2A +Condensin I
Condensin I
Wildtype 10 15 30 45 60
Control 10 15 30 45 60
Treated 10 15 30 45 60
1.0
0.8
0.6
0.4
0.2
0.0
−0.2

**Supplementary Fig. 8:** Characteristics of Helical variation in Degron lines across replicates. **a**, Replicate 1, quantiles of the second diagonal plotted as a function of time. Top: Control, Middle: Treated. Bottom: Coefficient of variance for the quantiles as function of time during mitotic entry. **b**, Replicate 1, Spearman correlation between second diagonal quantified signal across conditions and timepoints. **c**, Replicate 2, quantiles of the second diagonal plotted as a function of time. Top: Control, Middle: Treated. Bottom: Coefficient of variance for the quantiles as function of time during mitotic entry. **d**, Replicate 2, Spearman correlation between second diagonal quantified signal across conditions and timepoints.

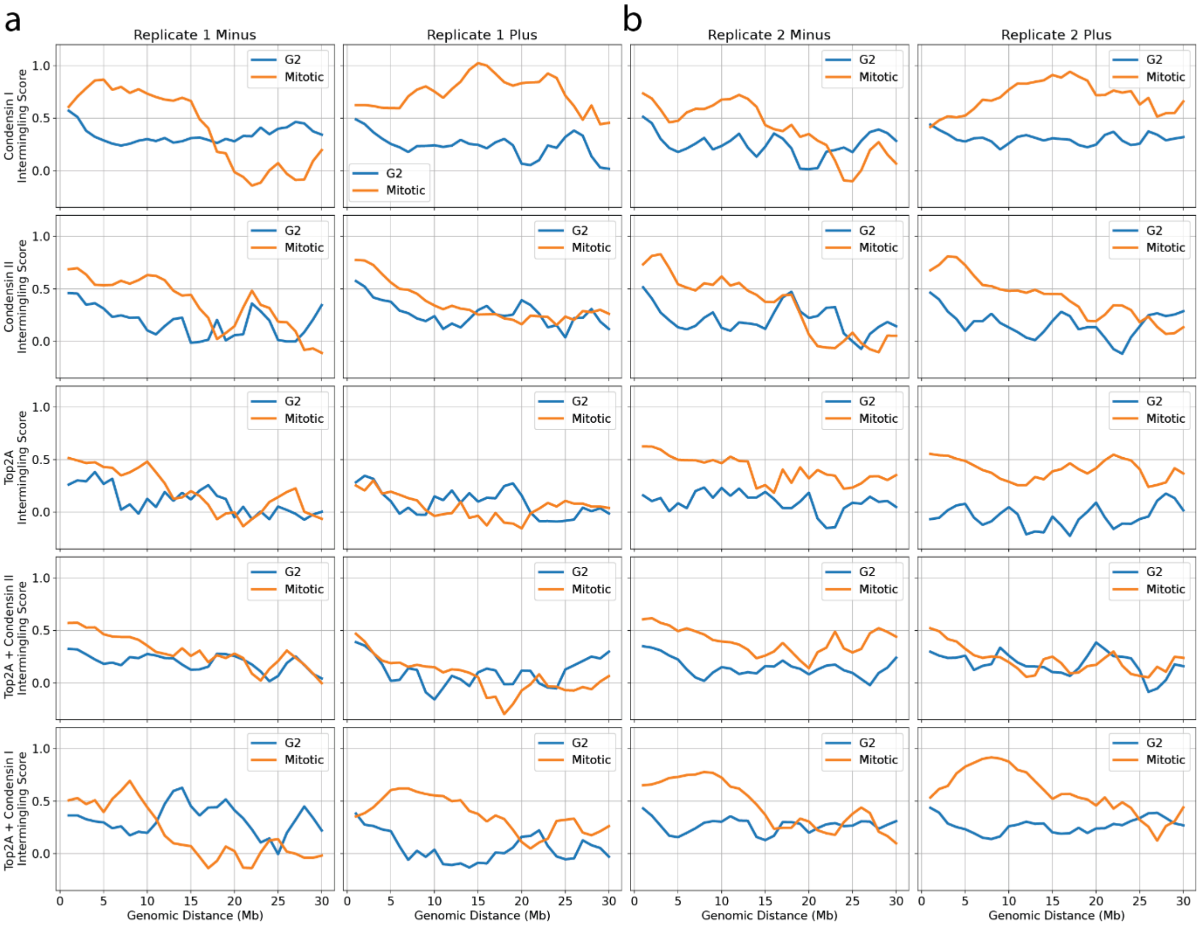


**Supplementary Fig. 9:** Intermingling scores for Degron cell lines across replicates, treatments, and cell cycle stage. **a**, Replicate 1, intermingling scores as function of genomic distance, blue is G2 and orange is prometaphase (mitotic). Control (left), Treated (right). **b**, Replicate 2, intermingling scores as function of genomic distance, blue is G2 and orange is prometaphase (mitotic). Control (left), Treated (right).
